# Disentangling mutation and selection at the codon level enables forecasting of viral evolution

**DOI:** 10.64898/2026.12.09.772668

**Authors:** Oscar A MacLean, Kieran Lamb, Robert Strange, Sergei Kosakovsky Pond, Ke Yuan, Spyros Lytras, David L Robertson

## Abstract

Forecasting viral evolution is central to vaccine strain selection, variant characterisation, and genomic surveillance. Machine-learning models trained on viral sequence alignments conflate mutational accessibility with natural selection, while existing benchmarks typically rely on static laboratory assays or validation on phylogenetically leaky test/train splits. Here, we explicitly separate mutation from selection under a zero-leakage validation framework spanning 149 held-out clades across 16 genes from four human RNA viruses: influenza A/H3N2, SARS-CoV-2, respiratory syncytial virus, and hepatitis C virus. We advance two complementary codon-level engines, a compact phylogenetic transformer (DCASM) and a deterministic maximum-likelihood Markov model (HyPhy 3 Forecast), and evaluate both across variant emergence, post-emergence spread, and deep mutational scanning. Simple baselines pairing neutral nucleotide clocks with historical amino acid frequencies already capture much of pathogen variants’ spread. Even so, both DCASM and HyPhy 3 Forecast improve discrimination of viral spread across all four RNA viruses and achieve state-of-the-art forecasting for nonsynonymous and synonymous variation. Partitioning all 2,790 successful lineages’ high frequency mutational “winners” by training history reveals why forecasting plateaus: 98.2% of successful variants re-use amino acids previously observed at the same site, whereas genuinely novel replacements are uniformly penalised by every model. We demonstrate how calibrated mutation-selection models can use quantified historical constraints to accurately forecast the future, and flag departures from historic selection as low-probability outliers.

## Introduction

Protein language models (PLMs) train on sequence data, which are shaped by distinct evolutionary processes: underlying mutational processes and selection pressures. The subset of possible protein variation which has the opportunity to emerge and be tested by selection is highly biased and constrained by mutational accessibility. The accessibility of an amino acid replacement is driven by both the number of nucleotide mutations required, and the biased relative probabilities of each nucleotide change (Yampolsky & Stoltzfus, 2001; Stoltzfus, 2006). The variance in mutational accessibility of different amino acid replacements can overwhelm the fitness differences between them, dominating the evolutionary signal (Gunnarsson and Babu 2023). PLMs trained with masked language learning see a product of both selection and mutation, as their input data does not partition these processes, and primarily capture evolutionary statistics of co-occurring sequence motifs (Zhang et al., 2024). Over very long periods of evolutionary time, mutational constraints can become weaker as more of the probability space is explored. Although viruses are fast evolving, genomic datasets of a single virus rarely span more than a few decades or so of evolution. Consequently, the impact of these mutational supply constraints on observed sequence diversity can be substantial.

Recent work has established that explicitly separating mutational supply from selective preference improves variant modeling (Bloom and Neher, 2023; Johnson et al., 2025; Matsen et al., 2026; MacLean et al., 2026). Matsen et al. (2026) introduced a novel framework called Deep Amino acid Selection Model (DASM) for training protein-specific models. DASM aims to isolate the selective landscape of a protein by explicitly providing mutational accessibility probabilities during training and inference. The model trains on parent child pairs from within a phylogeny and explicitly provides codon substitution probabilities based on nucleotide level processes. This allows isolation of a selection term which is theoretically unbiased by the mutational process. They developed and applied this model on antibody maturation datasets and found state of the art performance using far fewer parameters than comparator models.

Applying sequence-based forecasting to acute and chronic human viral surveillance raises two important questions that existing benchmarks rarely address independently. First, because classical phylogenetic mutation–selection models (Halpern and Bruno, 1998; Yang and Nielsen, 2008; Rodrigue et al., 2010) already formulate reversible codon substitution generators from first principles, when does deep neural complexity actually outperform parsimonious, deterministic phylogenetic modeling—or a simple lookup of historically tolerated amino acids? Second, any model fitted to historical sequences implicitly assumes stationary selective constraints. How much of evolutionary forecasting therefore reflects the recurrence of previously tolerated states, and how do models respond when a viral clade evolves genuinely novel replacements?

To answer both questions rigorously, we propose two novel and complementary mutation–selection frameworks: a deep neural architecture and a deterministic maximum-likelihood phylogenetic engine, and benchmark them against an explicit four-rung “George Box” hierarchy of null baselines:

1. **DCASM** (Deep Codon Amino acid Selection Model). Building on Matsen et al. (2026), we adapt parent–child phylogenetic learning specifically for viral genomes with complex nucleotide mutation processes and phylogenetic uncertainty (Figure 1). Alongside compacting the transformer encoder from five layers (∼4 × 10^6^ parameters) to three layers (∼4.5 × 10^5^ parameters), we add seven viral adaptations detailed in Methods: an explicit synonymous selection head (*ψ*), fourfold-estimated directional 4 × 4 clocks with host dinucleotide modifiers (M4), zero-anchored wildtype tanh bounds, internal–external branch weighting (I-E-W), a Muon+MAGMA optimizer, and marginal ancestral sequence reconstruction (mASR) on long branches.
2. **HyPhy 3 Forecast.** Extending classical site-level selection inference to include forecasting capability in HyPhy 3 (Wisotsky et al., 2020; Kim et al., 2026; Verdonk et al., 2026; Pond et al., 2026), we combine fixed-effects synonymous and nonsynonymous rate variation (FEL-SRV), Empirical-Bayes physicochemical distances across three properties (G+S-PRIME: hydropathy, isoelectric point pI, and volume), optional codon-pair synonymous exchangeabilities (MSS), and residence-time-weighted internal-node ancestral amino acid preferences (AncAA) into a closed-form reversible 61 × 61 codon CTMC generator per site, evaluated via subtraction-free Poisson uniformization and lossless tip-compression scaling on CPU alone.

**Figure 1.**
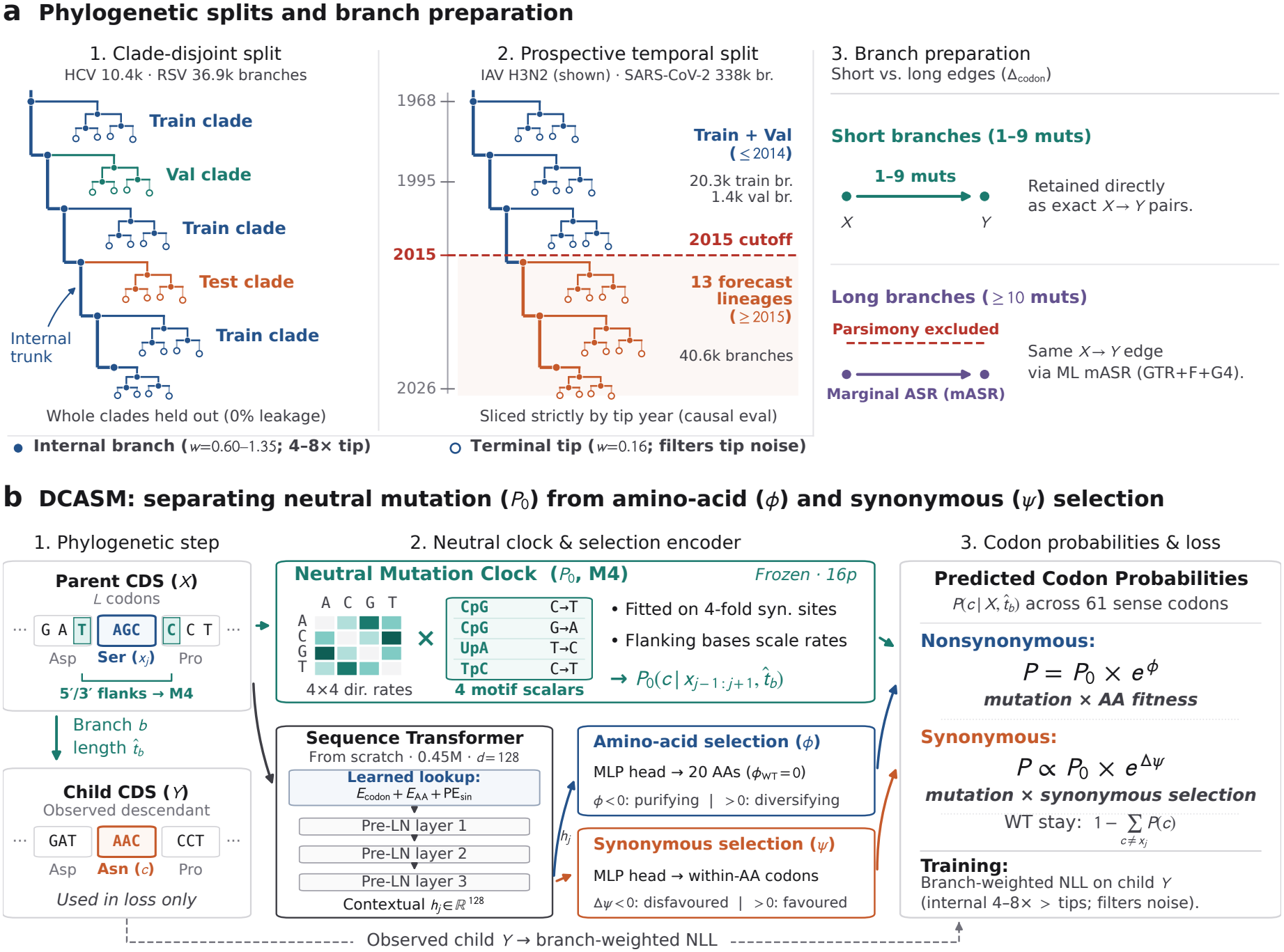
Model structure diagram. **a) Phylogenetic inputs to produce parent-child pairs for modelling.** Training and validation data is always phylogenetically separated so that validation data form isolated monophyletic clades. Rather than using the UShER parsimony for all input, branches longer than 9nt are re-estimated with marginal ancestral reconstruction (mASR, GTR+F+G4), whilst shorter branches are retained directly.. **b) DCASM architecture** First a neutral mutation model is estimated from fourfold synonymous sites within the phylogeny (directional 4×4 matrix with four dinucleotide rate modifiers to reflect host-driven mutation pressures), this yields the neutral mutation probabilities for each codon P_0_. Second parental sequences are dually embedded as codons and amino acids into a three layer transformer encoder (∼450,000 parameters total) to predict two per site selection parameters: 1) a nonsynonymous phi (*φ*) and 2) synonymous psi (*ψ*) across the model. These are then combined with P_0_ in a likelihood function to predict the child sequence and the neural net is optimised with branch-weighted negative log-likelihood across the training phylogeny (weighting internal branches above terminal tips).

We evaluate all models under a strict zero-leakage protocol across four human RNA viruses: 16 gene corpora and 149 held-out clades (spanning influenza A/H3N2 HA, RSV-A and RSV-B F and G, HCV 1a E1/E2 and NS3/4A, and nine SARS-CoV-2 genes) against a four-rung baseline ladder of increasing complexity alongside numerous external comparator models. Our main results use H3N2 HA as the focal example, as it has a well sampled and relatively deep phylogeny. Stratifying clade winners within a lineage (top 5% highest frequency mutational variants) by whether target residues appeared in the training phylogeny reveals that viral forecasting is overwhelmingly historical constraint interpolation (98.2% of all 2,790 clade winners are historical re-visits), while previously unseen adaptations trigger a universal likelihood penalty that turns calibrated phylogenetic baselines into quantitative detectors of out-of-distribution evolutionary novelty.

## Results

### Fourfold mutational clocks and branch-persistence filtering

The mutation matrix is a key component of the model, the more accurate it is, the more accurate the selection inference can be, avoiding the confounding of selection and mutation biases common to many PLMs (MacLean et al. 2026). We first tested the H3N2 Pauly et al. (2017) matrix derived from GFP mutations in MDCK cell lines. We found this poorly fit our observed data (ΔAIC=+14,571 relative to M4; Figure 2a), and led to degraded selection inference and DMS correlations (Supplementary Figure 1), showing that in vitro fluctuation rates do not transfer reliably to circulating human viruses. As such, we inferred the mutation parameters from the tree using fourfold synonymous sites across our pre 2015 H3N2 tree which contains 20,271 mutation-containing branches (vs 98,873 across the full 1968-2026 H3N2 HA tree). We measured rates from sites where they were fourfold synonymous at the start and end of the relevant branch. We found the best fitting model by AIC was a non-reversible 4×4 matrix with four dinucleotide rate modifiers (M4). The rate modifiers were CpG C→T, CpG G→A, UpA T→C, and TpC TC→TT.

**Figure 2.**
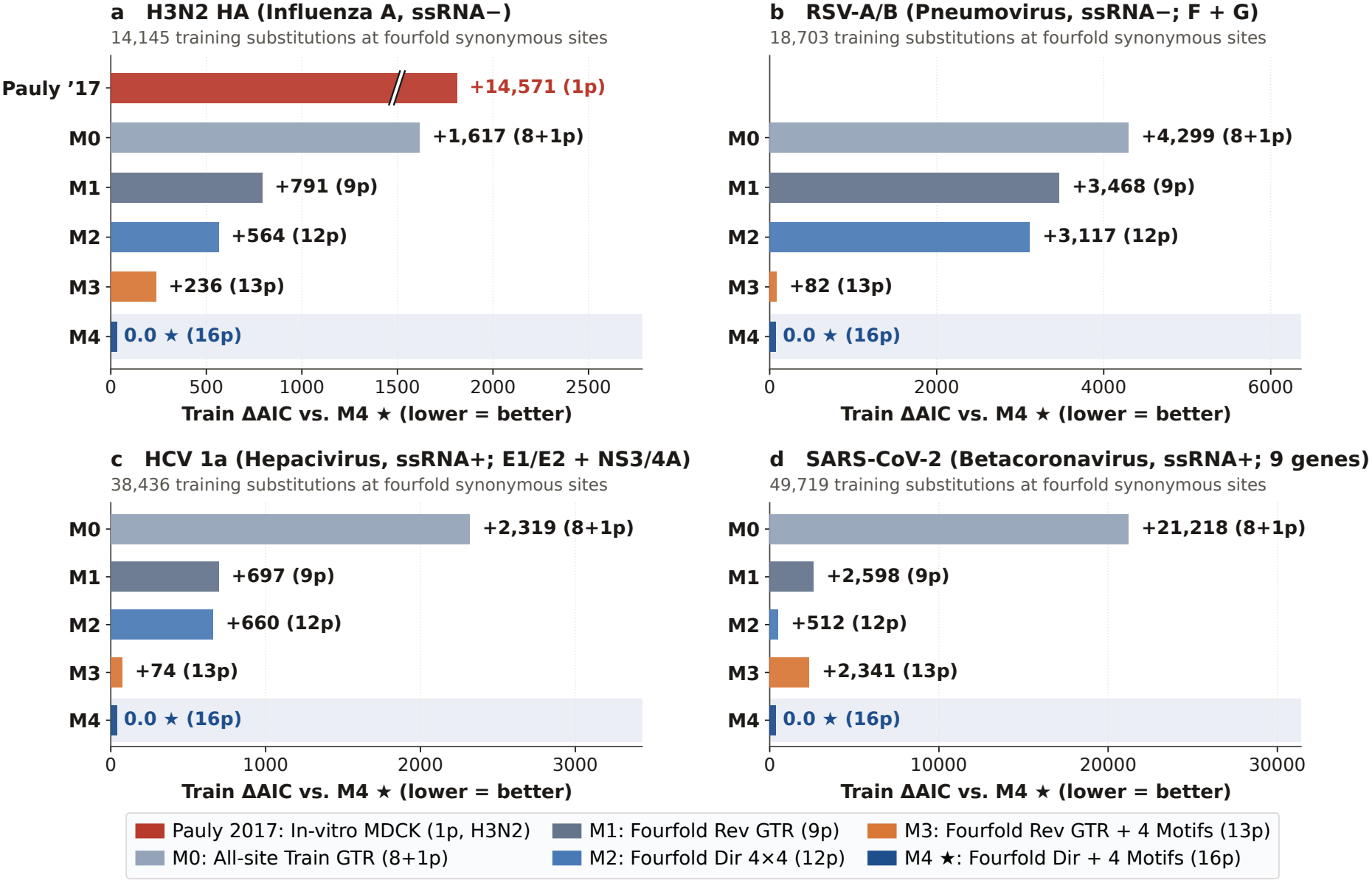
Synonymous model optimisation across four viral phylogenies comparing AIC relative to M4 for M0 (all-site GTR+F), M1 (fourfold reversible GTR+F), M2 (fourfold directional 4×4), M3 (M1 with four dinucleotide modifiers), and M4 (directional M2 with the same four dinucleotide modifiers). Panels show **a) influenza A/H3N2 HA** (including Pauly et al., 2017 in vitro matrix), **b) RSV-A/B** (F and G combined), **c) HCV genotype 1a** (E1/E2 and NS3/4A combined), and **d) SARS-CoV-2** (nine genes). Model M4 is favored across every virus despite distinct pathogen-specific mutational asymmetries.

Over-parameterised mutation models risk conflating neutral mutation probabilities with selection signatures. Comparing internal to external H3N2 branches at fourfold sites revealed lower transition to transversion ratios on external branches (3.56 vs 3.95 internal) alongside a weaker CpG C→T rate multiplier (1.69× vs. 2.15× internal). By contrast, nonsynonymous-to-synonymous ratios (NS/S) varied across branch depths within our training trees (Supplementary Figure 2), reflecting incomplete purifying selection on terminal lineages (Pybus et al. 2007). NS/S declined gradually from 0.74 on terminal tips to 0.30 in the deepest H3N2 internal branches. RSV-A/B exhibited the same purifying selection gradient, whereas HCV showed flatter branch-depth profiles. To prevent transient deleterious load from diluting selection inference, DCASM and HyPhy 3 Forecast downweight terminal tips during selection optimisation via internal-external weighting, but upweight mutational inference at those sites. To keep consistency with the HA-80 model of Lytras et al. (2026) and avoid test-validation corruption with our evolutionary forecasting lineages, our primary H3N2 training cutoff stops before 2015 (21,687 deduplicated branches—20,271 training and 1,416 validation—out of 98,873 across the full 1968–2026 H3N2 HA tree, withholding 78.1% of the full phylogeny as a conservative stress test; Supplementary Figure 3 details the 59,558-branch evaluation split combining these 21,687 pre-2015 branches with the 37,871 mutation-containing branches across the 13 post-2015 lineages, from 40.6k total lineage branches in Figure 1a).

### Prospective influenza A/H3N2 forecasting

To test the capacity to predict real world viral evolution, we test the models on the evolutionary history of a series of 13 H3N2 lineages which spanned from 2015 to 2026. Using the synonymous and nonsynonymous alleles observed in the population, we predict first what would emerge from the ancestral root sequence, and then second spread the most after emergence. The dataset tests a minimum of 217 nonsynonymous and 294 synonymous mutations, up to a maximum of 1,264 and 867 respectively in each lineage for a combined total of 13,926 unique lineage-variant events across 539 variable H3 HA alignment sites (up to 536 variable sites in a single lineage, Supplementary Table 1; 13,525 events fall strictly within the 535 mapped mature H3 sense codons). We further validate the biology captured by the DCASM by investigating the correlation of the different models’ to four H3N2 deep mutational scanning (DMS) datasets (cell entry, sera escape, preference ratio and pH stability). We then assess the generalisability of these models by comparing the same traits, variant emergence, spread and DMS on hepatitis C virus (HCV) and respiratory syncytial virus (RSV). We compare results on these virus datasets across a range of different models, using 7 seeds for focal IAV, RSV, and HCV neural phylogenetic runs and 3–7 seeds across SARS-CoV-2 genes and comparator or auxiliary models (3 seeds for EVEscape and the scaling/ablation runs in Figure 5d–e and Supplementary Figures 1, 8, and 9) to maximise the assessment accuracy of each approach.

First, we test binary prediction of which nonsynonymous codon variants emerge within circulating H3N2 lineages (Figure 3A). Our selection-free M4 directional mutational model (AUROC = 0.974) outperforms all models without an explicit mutation engine, including antiGen, GEMME, ESCOTT, ESM-2, EVEscape, and a logistic regression combining all four H3N2 DMS assays. Coupling explicit mutational information with selection improves this further to AUROC = 0.982 for DCASM and OG NetamDASM, 0.981 for HyPhy 3 Forecast, and 0.978 for HyPhy3-DeMaSk. To isolate real-world protein fitness from mutation, we next ask: of the amino acid replacements that emerge, which spread the most (top 5% frequency; clade winners; Figure 3B)? Full DCASM slightly outperforms its selection parameter *φ* alone (AUROC = 0.755 vs 0.741); alongside mutational accessibility alone (0.624), this suggests that mutations emerging earlier have more chance to outcompete later arrivals, and evolving multiple times helps escape genetic drift. DCASM ranks first (0.755, 95% CI [0.709, 0.800]), closely followed by HA-80 (0.751), HyPhy 3 Forecast (0.749), antiGen (0.738), and OG NetamDASM (0.735). Whilst overlapping site-cluster CIs across these 13 nested lineages limit single-virus separation (paired multi-virus tests across 55 clades in Supplementary Figure 4), HyPhy 3 Forecast matching deep neural baselines highlights the strength of explicit phylogenetic modelling.

**Figure 3.**
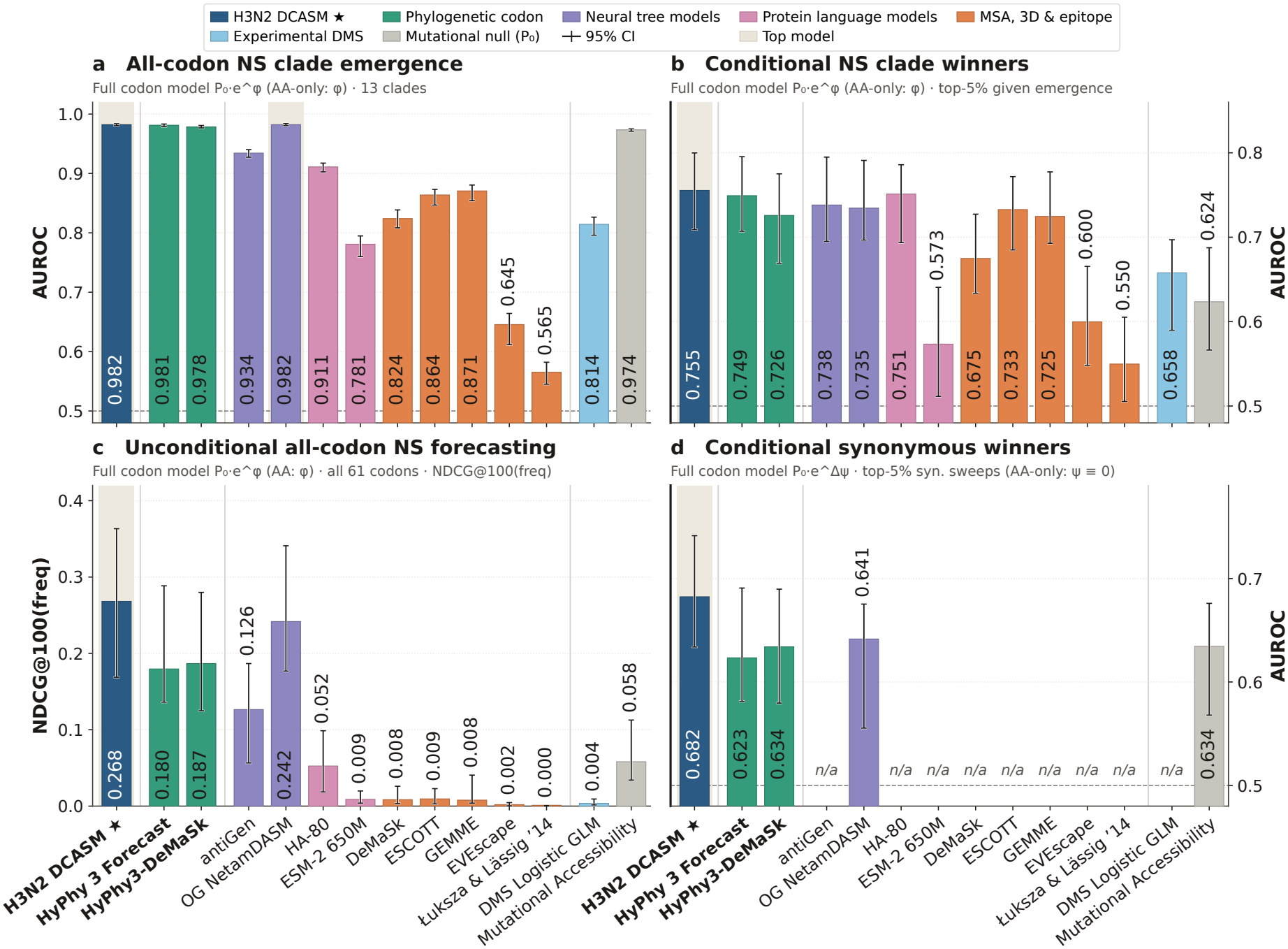
Evolutionary forecasting gauntlet on 13 post-training (2015–) H3N2 lineages. Bar values report medians across the 13 lineages (note: on macro-mean NDCG@100(freq), OG NetamDASM is 0.245 vs. 0.234 for DCASM, whereas on median DCASM leads at 0.268 vs. 0.242) with 95% confidence intervals from 2,000 site-cluster bootstraps and 7 independent training seeds for neural phylogenetic models (3 seeds for EVEscape). **a)** Binary prediction of whether all possible nonsynonymous variants are observed in each lineage (all-codon NS clade emergence). The neutral selection-free mutation model shows strong performance here (AUROC = 0.974), edged out by only the explicit mutation-selection models (DCASM = 0.982, OG NetamDASM = 0.982, HyPhy 3 Forecast = 0.981, and HyPhy3-DeMaSk = 0.978). **b)** Conditional win rate of observed nonsynonymous changes (AUROC of binary classification into the top 5% frequency winners). DCASM achieves an AUROC of 0.755 (95% CI [0.709, 0.800]), ranking marginally and non-significantly ahead of HA-80 (0.751), HyPhy 3 Forecast (0.749), antiGen (0.738), and OG NetamDASM (0.735), with substantial confidence-interval overlap among these models. **c)** Combined emergence and selection forecasting evaluated via linear relative-frequency NDCG@100(freq) (using each variant’s clade frequency as relevance across all 61 codons). H3N2 DCASM ranks first overall (NDCG@100(freq) = 0.268). **d)** Conditional synonymous clade winners (top 5% frequency among observed synonymous variants in each clade; n/a for amino-acid-only models). All models show more modest performance here, with H3N2 DCASM showing the only significant gain over the neutral M4 mutational clock (0.682 vs. 0.634; paired Wilcoxon p = 2.4×10^−4^).

Combining emergence and spread gives an unconditional forecasting task across all ∼30,800 candidate nonsynonymous codons per lineage root (535 mature HA sites; Figure 3C). Because AUROC saturates above 0.99, we use frequency-weighted NDCG@100 to upweight the highest-frequency winners. DCASM achieves NDCG@100 = 0.268 (95% CI [0.169, 0.363]), overlapping with OG NetamDASM (0.242), HyPhy3-DeMaSk (0.187), and HyPhy 3 Forecast (0.180), whilst outperforming antiGen (0.126), Mutational Accessibility (0.058), and HA-80 (0.052) across all 13 lineages. Uncoupled mutation-blind protein models (ESCOTT, ESM-2 650M, DeMaSk, GEMME, EVEscape, Łuksza & Lässig ’14) collapse near zero (0.000–0.009) as their top-100 lists are populated by mutationally inaccessible multi-nucleotide substitutions.

Finally, for conditional spread among circulating synonymous variants (top 5%; Figure 3D), DCASM leads all models capable of synonymous forecasting (AUROC = 0.682 vs 0.641 for OG NetamDASM, 0.634 for HyPhy3-DeMaSk, and 0.623 for HyPhy 3 Forecast). The raw M4 mutation model again predicts better than chance (0.634), suggesting more accessible variants have more opportunities to hitchhike. DCASM’s codon preference map further shows strong aversion to CpG-containing codons for most amino acids and strongest selection at the vRNA packaging region at the 3’ coding end of HA2 (Supplementary Figure 5).

Across the four H3N2 HA DMS datasets (evaluated at pure selection, *α* = 0), ESCOTT (*ρ* = 0.341), DeMaSk (*ρ* = 0.333), and GEMME (*ρ* = 0.314) perform strongly, but overall global prediction is led by HyPhy3-DeMaSk (*ρ* = 0.357, 95% CI [0.326, 0.387]; Figure 4a). Combining a phylogenetic site-by-site selection map with non-influenza DMS exchangeabilities thus outperforms models trained solely on mutationally constrained phylogenies. Within sites, DCASM falls to *ρ* = 0.06, whilst DeMaSk-based models perform best (*ρ* = 0.21–0.23; Figure 4b), indicating that global DMS power comes mainly from between-site variation. Stratifying by codon distance (Δnt = 1 vs Δnt = 2; Supplementary Figure 6) reveals systematic sign inversion in single-species neural models (DCASM, OG NetamDASM): unobserved 2-nt and 3-nt replacements remain closer to neutrality than accessible 1-nt changes penalised for failing to fix (Supplementary Figure 15), and aggregating distances often induces Simpson’s paradox. Because multi-nucleotide substitutions are rare in viral phylogenies, evolutionary DMS validations should be restricted to 1-nt replacements.

**Figure 4.**
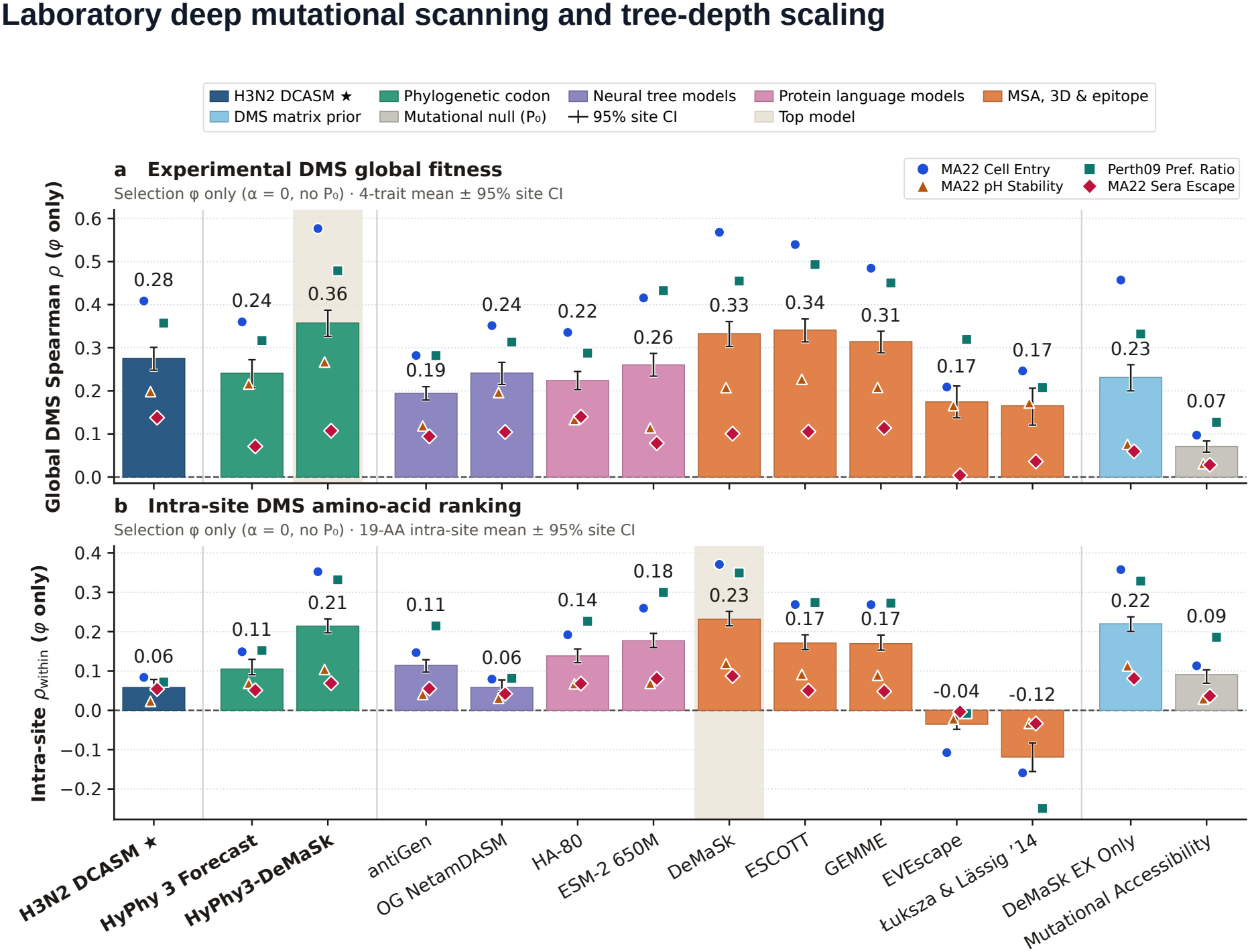
DMS prediction on four H3N2 DMS datasets. DASM/DCASM correlations use the nonsynonymous selection head parameter phi (*φ*) only, not any mutational probability P0 (aka mutational accessibility weighting alpha=0) **a)** showing spearman correlation across all sites and amino acids, The top performing models are HyPhy3 DeMaSk (0.357), ESCOTT (0.341) and DeMaSk (0.333). **b)** average across sites of intra-site spearman correlation of metrics, isolating if the model can identify the impact of specific amino acids, rather than just generic selective regimes of sites. The top performing models here all use the DeMaSk data from other DMS studies.

Temporal downsampling of the H3N2 tree—scaling phylogenetic space rather than branch counts—shows that both models improve monotonically with tree depth (Figure 5d–e; Supplementary Figure 7). HyPhy 3 Forecast beats neutral mutation-rate predictions even at the extreme 1970 cut-off (90 branches), whereas DCASM requires more data, overtaking neutrality at 1985 for DMS and 1995 for nonsynonymous variant forecasting.

**Figure 5.**
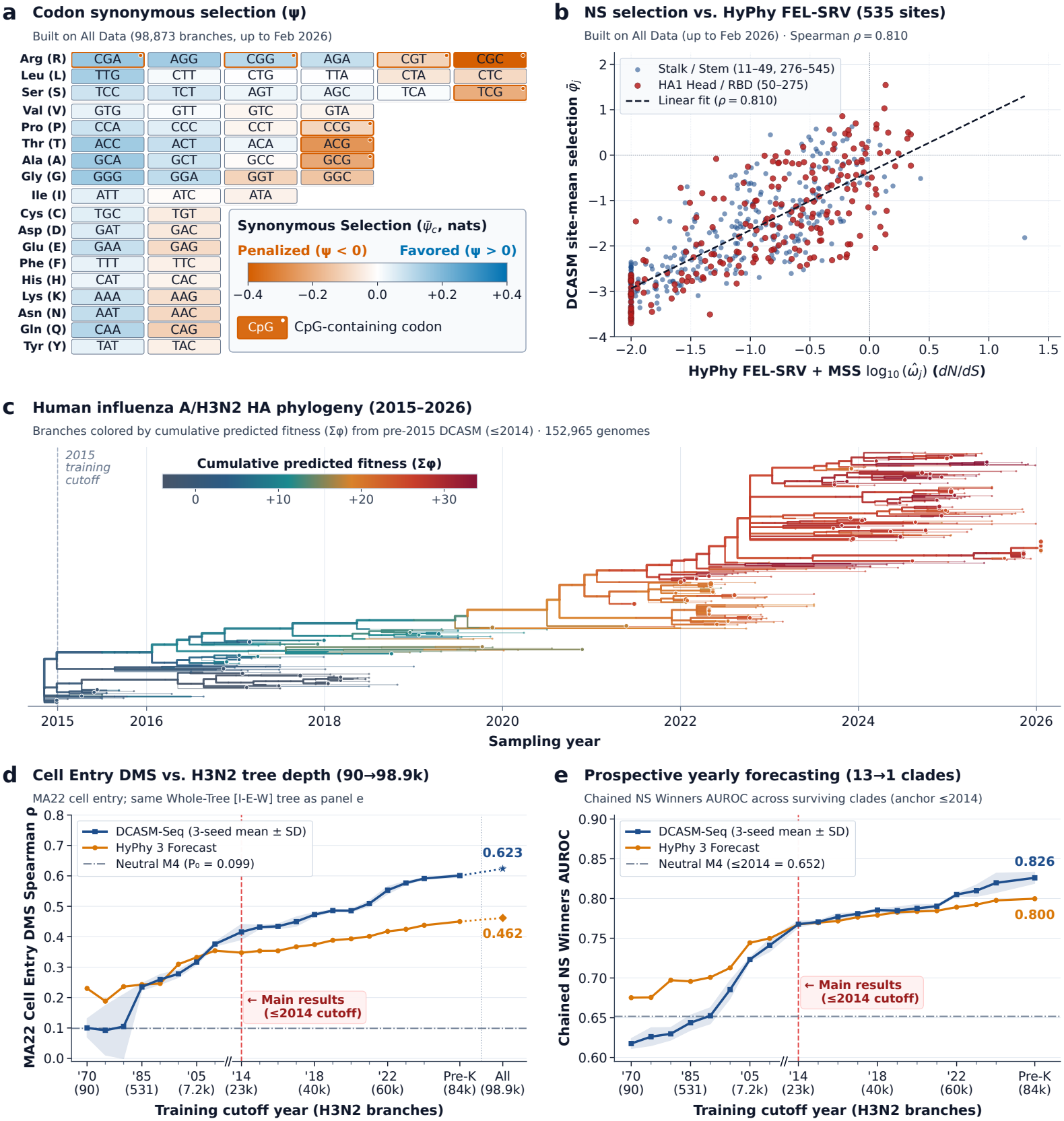
DCASM output examples. **a)** H3N2 HA synonymous selection map showing which codons are favoured for each amino acid over the protein adjusting for mutation bias. **b)** Comparison of each H3N2 protein site’s selective profile under DCASM (y) and HyPhy FEL-SRV + MSS log10(*ω*) (x). **c)** DCASM’s cumulative predicted fitness changes from its predicted mutation fitness scores for each amino acid replacement at each branch along the post-2015 human influenza A/H3N2 HA phylogeny (2015–2026; 152,965 genomes), scored using DCASM trained only on samples from ≤2014. For every branch, each amino acid replacement is scored (*φ*) conditioned on its ancestral parent sequence and summed cumulatively from the 2015 root; branch thickness and node size scale with descendant clade size. **d)** H3N2 cell entry DMS prediction accuracy (y) by DCASM and HyPhy3 models trained with increasing tree data from a 1970 cut off to a full phylogeny in 2026, branch numbers are given under the year cut off. **e)** Forecasting accuracy of lineage evolution with increasing amounts of training data. The 13 validation lineages are plotted with a winner-weighted Chained Matched-Lineage Index (Bailey et al. 1963) to avoid spurious trends as easier to predict lineages switch out of the testing data into training data with later time cut offs.

### Cross-viral evaluation across RSV, HCV, and SARS-CoV-2

We also applied our method to three additional viruses which have broad sequencing data and public DMS datasets: SARS-CoV-2, respiratory syncytial virus (RSV), and hepatitis C virus (HCV). We did not pool information across genes or subtypes for mutation rate inference. The synonymous selection maps for RSV,HCV and SARS-CoV-2 are shown in Supplementary Figures 8, 9, and 10 respectively.

For Human RSV (subgroups A and B), we tested our set of models on predicting synonymous and nonsynonymous variant emergence and spread across 16 held-out deduplicated parallel clades (8 RSV-A and 8 RSV-B) across the fusion (F) and attachment (G) surface glycoprotein genes (32 gene-clade benchmarks; 3,906 held-out branches carrying 4,243 synonymous and 2,727 nonsynonymous mutations). We found the top two models for both conditional (HyPhy 3 Forecast AUROC = 0.709, DCASM = 0.700) and unconditional RSV Winner forecasting (DCASM NDCG@100(freq) = 0.396, HyPhy 3 Forecast = 0.381) were DCASM and HyPhy 3 Forecast. We additionally tested the models on predicting experimental 293T-TIM1 pseudovirus cell-entry fitness (9,296 substitutions), five monoclonal antibody escape profiles, and polyclonal human sera neutralization escape (8,667 substitutions) across 504 RSV-A Long F ectodomain sites using the deep mutational scanning dataset from Simonich et al. (2026), finding HyPhy3-DeMaSk topped global DMS results across all mutations (pooled *ρ* = 0.301 vs. 0.262 for DCASM) and at Δnt = 1 for cell entry (*ρ* = 0.535 vs. 0.505 for DCASM) and 5-mAb escape (*ρ* = 0.141 vs. 0.116), whereas DCASM ranked first on human polyclonal sera escape at Δnt = 1 (*ρ* = 0.302 vs. 0.284 for HyPhy3-DeMaSk and 0.258 for HyPhy 3 Forecast). Exhaustive results for RSV can be found in Supplementary Figure 11. For HCV 1a we tested the models on variant emergence and spread in the 10 held-out clades (3 in E1/E2 and 7 in NS3/4A with 1,897 held-out branches combined; Supplementary Table 3), evaluating both synonymous and nonsynonymous variation. With wide confidence intervals for all models, Whole-Tree [I-E-W] HyPhy 3 Forecast achieved the highest conditional winner AUROC at 0.759, ahead of GEMME (0.749), ESCOTT (0.719), and DCASM (0.692). We additionally tested predicting in vivo evolution using the chronic patient quasispecies datasets from Tisthammer et al. (2022). DCASM shows strong forecasting capability for HCV quasispecies from Tisthammer, perhaps suggesting the intra-host environment is a more predictable one with more variation under strong purifying selection visible. DCASM produces an AUROC of 0.873 for nonsynonymous variation and 0.902 for synonymous vs. 0.825 and 0.926 for HyPhy 3 Forecast. Finally, we evaluated escape from monoclonal antibody data (AR4A, AR5A, and IGH526 alanine-scanning DMS across 551 E1/E2 substitutions from Gopal et al., 2017): an Δnt = 1 distance filter left 271 mutations, on which ESCOTT showed the highest predictive value at *ρ* = 0.28 (followed by EVEscape at *ρ* = 0.27 and GEMME at *ρ* = 0.26), with DCASM and HyPhy 3 Forecast showing weaker performances (*ρ* = 0.12 and *ρ* = 0.18, respectively). An exhaustive HCV 1a assay-by-assay comparison can be seen in Supplementary Figure 12.

For SARS-CoV-2, across the 94 held-out clades, HyPhy 3 Forecast consistently shows the strongest performance of all models in predicting nonsynonymous clade winners (mean AUROC 0.832 vs. 0.821 for DCASM; mean rank 1.55 vs. 3.35), as well as synonymous clade winners (mean AUROC 0.889 vs. 0.884; mean rank 1.70 vs. 3.60). Conversely, on Δnt = 1 experimental DMS predictions across the four profiled proteins (five assays: Spike cell entry, Spike polyclonal sera escape, PLpro, Nucleocapsid folding, and Mpro), DCASM leads all models in 5-assay mean Spearman correlation (*ρ* = 0.345, or 0.407 across the four non-sera proteins; DMS rank 2.20), ahead of HyPhy 3 Forecast (*ρ* = 0.285; 0.344 non-sera; DMS rank 5.25), while OG NetamDASM ties closely (*ρ* = 0.344 across all five rows and 0.409 across the four non-sera proteins; DMS rank 2.14). We also benchmarked the viral-DASM implementation of Haddox et al. (2026), which achieves strong nonsynonymous winner forecasting (mean AUROC 0.827; rank 2.76) and competitive Δnt = 1 DMS correlation (mean *ρ* = 0.306; 0.356 non-sera; rank 3.80), but weaker synonymous forecasting (mean AUROC 0.867; rank 6.40), placing third overall (scaled rank 4.41; 5 wins) ahead of HyPhy3-DeMaSk (4.55; 2 wins), antiGen (5.06), and EVEscape (5.67). Across the unified 23-task pan-proteome benchmark (9-gene nonsynonymous and synonymous clade winners plus five Δnt = 1 DMS assays across 10 models on a 1–10 scale), HyPhy 3 Forecast ranks first overall ahead of DCASM (mean scaled rank 2.41 with 13 outright wins vs. 3.20 with 3 wins; Supplementary Figure 13).

### Evolutionary Forecasting Is Primarily Historical Interpolation: Genuine Innovation Appears as Low-Probability Outliers

Following George Box’s principle of parsimony, under which added complexity must improve on simpler approximations (Box, 1976), we framed our four-virus benchmark (149 held-out clades across 16 genes) as a hierarchical ablation, testing what each layer of model complexity adds over a simpler baseline (Figure 6a–b). Starting from neutral nucleotide rates alone (conditional nonsynonymous AUROC 0.43–0.71), weighting by raw training-tip amino acid frequencies (MGTR3×4 × HistAA, combining the reversible GTR + CF3×4 neutral clock with raw tip frequencies) already captures much of the spread signal (0.65–0.78). However, raw tip frequencies conflate fitness with sampling effort, overweighting densely sequenced outbreak clusters. HyPhy 3 Forecast replaces tip counts with phylogenetic tree structure, weighting ancestral amino acid preferences by branch residence time alongside site-level selection; this lifts conditional winner AUROC by +0.04 to +0.11 across all four viruses (95% CIs excluding zero in each; Figure 6a). Currently, though, HyPhy 3 fits a single tree-wide, stationary fitness function and cannot condition on sequence context or capture epistatic shifts as genetic backgrounds evolve. Adding sequence context in DCASM gives comparable ranking (+0.04 to +0.05 raw point lift, or +0.04 to +0.06 bootstrap mean lift over tip frequencies, with the HCV bootstrap CI crossing zero) and the largest conditional log-likelihood gains over neutrality on every virus (+0.41 H3N2, +0.19 RSV-A/B, +0.84 HCV 1a, and +0.28 SARS-CoV-2 nats/mutation, versus +0.26, +0.18, +0.68, and +0.18 for HyPhy 3; Figure 6b). Note that this likelihood comparison is not strictly symmetric, as DCASM uses the directional M4 clock whereas HyPhy 3 currently uses reversible GTR + CF3×4 (most consequential on SARS-CoV-2, where a strongly directional C→U bias shifts AIC by 2,086).

**Figure 6.**
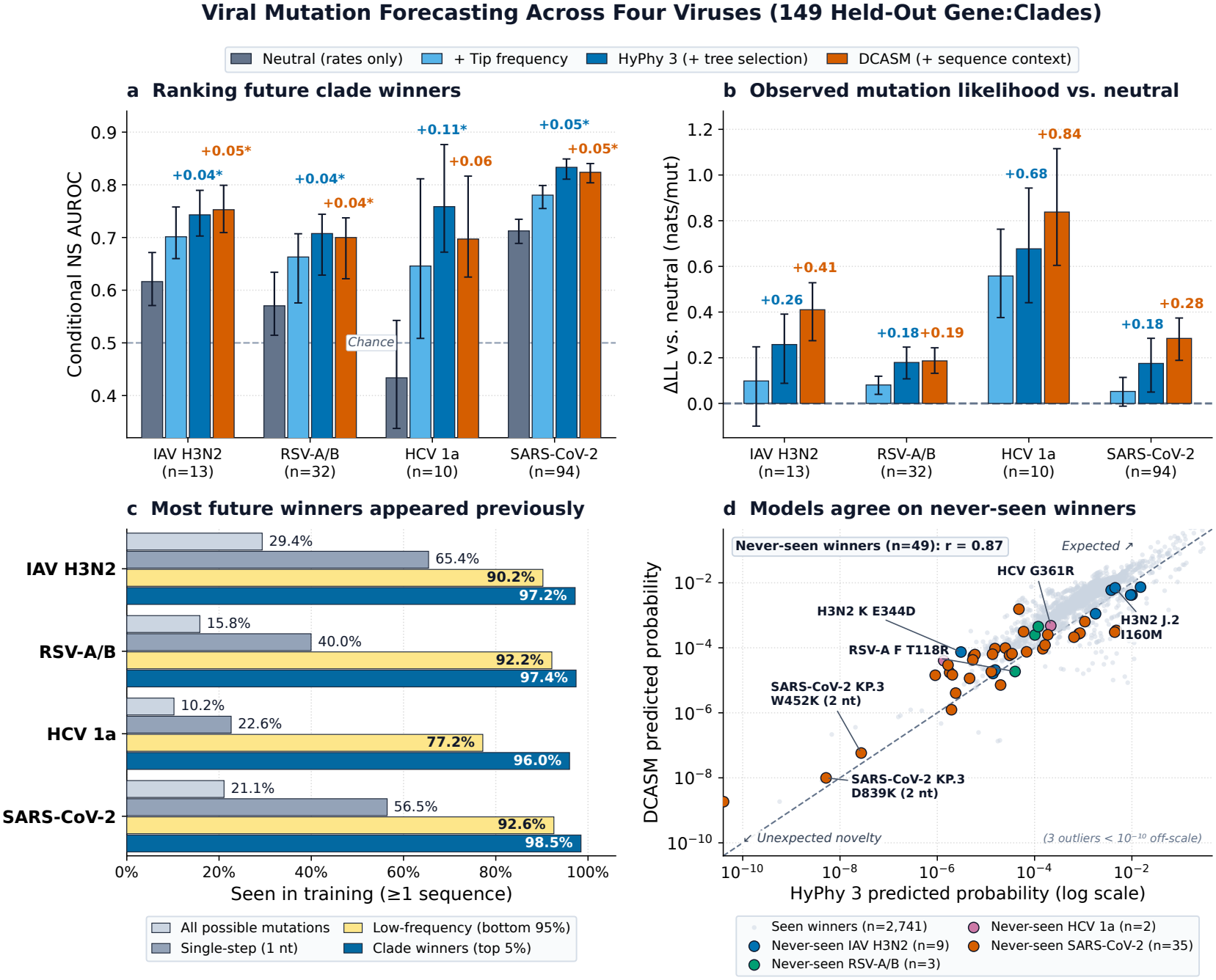
Model performance ladder, historical mutation reuse, and novelty agreement across four viruses (16 gene datasets, 149 held-out clades). **a)** Conditional nonsynonymous Clade Winners AUROC (obs > 0 macro-mean with 95% site-cluster bootstrap CIs) across four progressively richer models: Neutral mutation (rates only, CF3×4), Mutation + history (reversible GTR + CF3×4 neutral clock × raw tip amino acid frequencies, MGTR3×4 × HistAA), HyPhy 3 (phylogenetic tree and site-specific selection), and DCASM (7-seed deep-learning sequence-context model). Numbers above bars show paired AUROC lift over Mutation + history (* denotes 95% bootstrap CI excluding zero). **b)** Conditional nonsynonymous log-likelihood gain (ΔLLN, nats/mutation; 95% bootstrap CIs) relative to the Neutral mutation baseline (0.00, dashed line) for the same models as panel a); DCASM leads across all four viruses (+0.41 H3N2, +0.19 RSV-A/B, +0.84 HCV 1a, +0.28 SARS-CoV-2). **c)** Fraction of mutations previously seen (≥1 sequence) in training data across all possible mutations (10.2–29.4%), single-nucleotide mutations (22.6–65.4%), low-frequency non-winners (bottom 95%; 77.2–92.6%), and Clade Winners (top 5%; 96.0–98.5%; 2,741/2,790 pooled). **d)** Predicted mutation probability (log scale) from HyPhy 3 vs. DCASM across all 2,790 Clade Winners (grey: 2,741 previously seen; coloured: 49 never-seen winners show r=0.87, Spearman *ρ*=0.91; correlations of r = 0.844, *ρ* = 0.850 across all variants), showing tight cross-architecture agreement in flagging rare evolutionary novelties. Unseen have lower predicted probabilities on average.

Splitting all 2,790 clade winners by whether the target amino acid appeared in the training alignment explains why these different architectures hit a similar ranking ceiling (Figure 6c). Previously sampled residues make up only 10.2–29.4% of possible nonsynonymous changes, yet account for 98.2% of clade winners (2,741/2,790; 96.0–98.5% per virus), with zero winners at historically invariant sites. Raising the replay threshold from ≥1 to ≥10 training tips still leaves 88.9% of winners as historical replays, ruling out singleton sequencing noise. However, of the bottom 95% frequency non-winners, 77.2–92.6% (92.1% pooled) also appeared previously, showing that prior observation alone is far too blunt a filter for high fitness; within the Seen stratum, both HyPhy 3 and DCASM still beat raw tip frequencies (pooled Seen AUROC lift +0.042 to +0.084 for HyPhy 3 and +0.028 to +0.072 for DCASM; macro-mean +0.040 to +0.104 and +0.013 to +0.050, respectively). Across the 49 strictly never-seen winners (42 1-nt and 7 multi-nt), conditional log-likelihood drops below neutrality for every historical model (−0.35 to −0.82 nats for HyPhy 3; −0.22 to −0.44 nats for DCASM). Even so, HyPhy 3 and DCASM agree closely on the probabilities assigned to these unseen winners (r = 0.870, *ρ* = 0.912; Figure 6d). Forensic inspection of the four extreme SARS-CoV-2 NSP2 outliers in JN.1.4 (G47K, I58K, A59K, W60K; all →AAA—three off-scale below 10^−10^ and I58K at 10^−10.39^ at the left plot limit of Figure 6d) traced them to an ARTIC amplicon 3/4 poly-A sequencing/assembly artifact inducing parsimony long-branch attraction in public UShER trees; removing these four artifacts leaves n = 45 biological never-seen winners (42 1-nt and 3 2-nt) with even stronger cross-model Pearson agreement (r = 0.897, *ρ* = 0.886). Unseen H3N2 variants at hyper-variable antigenic sites with many prior states (such as J.2 I160M) retain relatively high probabilities, explaining why some unseen ranking skill persists in H3N2. By contrast, unexpected 1-nt shifts at conserved sites (H3N2 Clade K E344D, RSV-A F T118R, HCV G361R) and genuine 2-nt jumps (SARS-CoV-2 KP.3 D839K and W452K, where multi-step mutational rarity compounds the inferred penalty) fall out as extreme low-probability outliers, turning both frameworks into consistent detectors of evolutionary surprise.

## Discussion

We show here that explicitly disentangling mutation biases from natural selection produces state-of-the-art sequence-based viral evolutionary forecasting across four diverse human RNA viruses (Figures 3, 6, and Supplementary Figure 14). However, sequence models trained on historical data, using deep learning or maximum likelihood, all solve the same fundamental statistical problem: estimating historical selective constraints and projecting them forward for forecasting purposes under an implicit stationarity assumption. Evaluating 149 held-out clades across the four RNA viruses IAV H3N2, RSV-A/B, HCV 1a, and SARS-CoV-2 demonstrates that 98.2% of nonsynonymous Clade Winners (highest 5% frequency amino acid variants) were amino acids already observed at the same alignment site prior to clade divergence, and zero winners out of 2,790 occurred at a historically invariant column. Consequently, simple empirical amino acid counts combined with a neutral codon clock (MGTR3×4 × HistAA) immediately captures the majority of conditional spread signal (AUROC = 0.65–0.78). Framing this task as ”predicting evolutionary novelty” therefore obscures what models trained on a single phylogeny actually deliver: operational shortlisting grounded in persistent biophysically constrained purifying selection and mutational accessibility. This limitation grounds both of the novel methods tested here: DCASM and HyPhy3 Forecast.

This reality check also contextualises recent neural next-substitution frameworks trained on ancient cross-species phylogenies, such as antiGen (Specht et al. 2026), Pinion (Bedford et al., 2026), alongside DASM (Matsen et al., 2026; Haddox et al., 2026). All phylogenetically informed models strongly outperform phylogeny-blind masked language models, whose top-ranked candidates are dominated by mutationally inaccessible multi-nucleotide changes. Replacing raw tip counts with ancestral branch residence times and site-level selection in HyPhy 3 Forecast (building on Halpern and Bruno, 1998; Yang and Nielsen, 2008; Rodrigue et al., 2010) ranks first across the 23-task SARS-CoV-2 pan-proteome without GPUs or hyperparameter tuning (Supplementary Figure 13), whereas DCASM ranks first overall across the unified 23-task four-virus benchmark (Supplementary Figure 14) by exploiting sequence context, directional dinucleotide clocks, and synonymous selection. Comparing our two frameworks highlights a clear trade-off: deterministic HyPhy 3 Forecast is stronger on sparse or shallow trees, whereas DCASM achieves the largest conditional log-likelihood gains over neutrality on every virus (Figure 6B).

Several mechanistic principles hold consistently across our models. First, although biological equilibrium reflects mutation-selection balance, both underlying processes are strongly directional: Pauly et al. (2017) established directional influenza polymerase errors, innate host restriction leaves asymmetric CpG and UpA signatures (MacLean et al., 2021), and Yampolsky and Stoltzfus (2005) highlighted directional amino acid exchangeability. DCASM encodes directional fitness shifts and cross-codon dinucleotide modifiers directly in neural weights, whereas HyPhy 3 Forecast preserves exact time-reversibility while encoding evolutionary directionality by inferring sites’ preferences from ancestral nodes occupancy tilts (*φ_j_*_,*a*_). Second, non-stationary shifts in selection (epistasis, changing herd immunity) explain why multi-decade H3N2 training boosts DCASM more steeply than pre-2015 cut-offs. Third, RNA secondary structure (GORS) in HCV cleanly separates intrinsic synonymous selection from the clonal hitchhiking that confounds H3N2 HA synonymous frequencies; when an RNA stem-loop or CpG constraint penalises specific nucleotides, DASM has no synonymous residual head and is forced to absorb these penalties into *φ*, whereas DCASM’s rate-conserving *ψ* can absorb codon and RNA preferences, theoretically facilitating sharper *φ* inference (Wisotsky et al., 2020; Verdonk et al., 2026). Fourth, even when conditioning strictly on variants that already circulated, mutational accessibility remains tightly coupled to spread (Neutral M4 reaches AUROC = 0.62–0.71 on H3N2 and SARS-CoV-2) because more accessible mutations arise earlier and repeatedly across sublineages, helping them escape genetic drift and clonal interference (Strelkowa and Lässig, 2012).

Finally, our validation experiments demonstrate why static laboratory DMS assays cannot serve as the primary arbiter of evolutionary forecasting models. Global across-site DMS correlations (*ρ* = 0.33–0.36) are inflated by conservation differences between buried core and exposed surface sites and generic amino acid exchangeability (Tsishyn et al., 2025; Alpay et al., 2026). Within-site ranking suffers from 2-nt/3-nt codon-distance sparsity and sign inversion on shallow single-species phylogenies (Supplementary Figure 15). Moreover, DMS variance is dominated by strongly deleterious mutations that abolish folding or entry, whereas forecasting post-emergence spread requires resolving subtle fitness differences among variants that have already passed viability filters, alongside unmeasured immune and transmission pressures. Consequently, injecting cross-protein DMS exchangeabilities (DeMaSk) improves within-site DMS agreement yet consistently degrades prospective clade forecasting across all four pathogens.

Taken together, DCASM and HyPhy 3 Forecast demonstrate that utilising explicit evolutionary mechanics can produce a decisive leap in viral forecasting without requiring massive parameter counts or opaque black-box scaling. No single architecture serves as the Swiss Army knife of computational virology: HyPhy 3 Forecast engine delivers a fast, interpretable, GPU-free phylogenetic predictor that already beats published machine learning tools across diverse viral families. DCASM establishes how compact, evolutionarily grounded neural networks unlock superior probability calibration, synonymous and dinucleotide selection mapping. As public sequence datasets continue to expand with more viral sequences, the accuracy of the resulting viral evolutionary predictions will continue to scale.

## Methods

### Code availability

DCASM and HyPhy3-DeMaSk code available at https://github.com/omaclean/DCASM HyPhy 3 (including HyPhy 3 Forecast) available at https://github.com/veg/hyphy-3/ V-gTK available at https://github.com/centre-for-virus-research/V-gTK/tree/v.1.2.0

### Mutational model

To partition selection from mutation there needs to be a fixed mutational model to build selection on top of during deep learning. We tested six different mutational models 1) the directional 4×4 mutation matrix from Pauly et al. (2017) which gives polymerase error estimated from a reverse genetic system in MDCK cells. We then built M0–M4 mutation models iteratively building model complexity, these were fit to the training data and we used AIC model fit as an end point. M0 was GTR+F giving a reversible 4×4 matrix with 9 free parameters (5 relative exchangeabilities + 3 base frequencies, plus a fourfold rate-scaling scalar) were estimated from all of each focal gene’s coding sites from all the training portion of the tree. M1 was also GTR+F but estimated only from fourfold sites. M2 is a directional matrix estimated from fourfold only sites with 12 parameters allowing for asymmetric rates between pairs of nucleotides. M3 (9 reversible 4×4 nucleotide parameters + 4 dinucleotides motifs = 13 total parameters) is the fourfold site GTR+F M1 model but with four dinucleotide rate modifiers on top (CpG C→T, CpG G→A, UpA T→C, TpC TC→TT). M4 (12 directional 4×4 + 4 dinucleotides motifs = 16 total parameters) is the directional fourfold M2 model, with the same dinucleotide rate modifiers as M3.

### Sequence data

Sequences for influenza A, HCV, and RSV were retrieved from NCBI GenBank using our viral genome toolkit software (V-gTK), with Influenza A supplemented with GISAID records. Most recent collection/snapshot dates were 12 February 2026 for influenza A, October 2026 (database snapshot 4 October 2026; latest GenBank submission 23 September 2026) for HCV, and August 2026 (latest dated collection 17 August 2026; GenBank retrieval 4 November 2026) for RSV. Primary SARS-CoV-2 analyses used the public UShER mutation-annotated phylogeny of 8,473,220 genomes from GenBank, COG-UK, and CNCB (snapshot dated 28 November 2026; Turakhia et al., 2021; McBroome et al., 2021), with an independent V-gTK GISAID+GenBank high-QC Spike alignment (up to 17 November 2026) used for validation cross-checking.

For influenza A/H3N2 HA (prospective training cutoff ≤31 December 2014), 219,716 aligned H3N2 HA records (29,660 deduplicated pre-2015 tips spanning 1968–2014) yielded 21,687 branches (20,271 train, 1,416 validation; 8,750 internal and 12,937 terminal; the unpruned ≤2014 slice in the Figure 5d–e yearly tree-depth scaling curves retains 22,664 dated branches prior to clade-disjoint validation partitioning, while Supplementary Figure 3 displays the 59,558-branch evaluation split combining these 21,687 pre-2015 branches with the 37,871 mutation-containing branches across the 13 post-2015 lineages from the 98,873-branch full 1968–2026 phylogeny). For HCV genotype 1a, we used 7,010 sequences with 4,901 branches (3,834 train) for E1/E2 and 4,503 sequences with 5,505 branches (3,817 train) for NS3/4A. RSV comprised 42,755 QC-aligned genomes (23,984 RSV-A, 18,771 RSV-B; 37,128 deduplicated UShER tips), yielding 17,964 branches (14,615 train) for F (9,934 RSV-A, 8,030 RSV-B) and 18,941 branches (15,408 train) for G (10,548 RSV-A, 8,393 RSV-B). For SARS-CoV-2 (prospective training cutoff ≤31 December 2022), the public UShER phylogeny yielded 338,403 branches (241,721 train) across nine genes: Spike (63,381 branches; 49,461 train), RdRp (51,944; 39,860 train), Nucleocapsid (N; 49,517; 37,181 train), NSP2 (44,323; 32,114 train), ORF3a (43,489; 30,659 train), PLpro (22,341; 13,420 train), NSP6 (22,042; 14,661 train), Membrane (M; 20,807; 13,291 train), and Mpro (20,559; 11,074 train).

### Lineage diversity analyses

For the influenza A/H3N2 intra-lineage diversity analysis, we used the same lineages as documented in MacLean et al. (2026): C.1, D, E, E.2, G.1, G.1.1, G.1.3, G.2, and G.2.2, and subdivided the J-to-K lineage transitions into J, J.2, J.2.4, and K for a total of 13 lineages. We obtained the Nextclade/Nextstrain H3N2 subclade definitions as the root sequence for each lineage from https://github.com/nextstrain/nextclade_data/tree/master/data/nextstrain/flu/h3n2/ha/EPI1857216.

For SARS-CoV-2, RSV-A/B, and HCV genotype 1a, lineages were defined directly on their respective phylogenies as pairwise-disjoint monophyletic subtrees with zero shared tips or branches, excluding each clade’s incoming stem branch and pruning all held-out clades (and post-cutoff tips) before ancestral state reconstruction and model training to prevent descendant leakage. To exclude multi-sweep trunks, intermediate evolutionary ladders, and clonal or outbreak copy inflation, candidate clades were deduplicated to unique internal-stop-free coding sequences (CDSs) and screened for stacked internal nonsynonymous sweeps, reversion or temporal rise-and-fall sites, and (in SARS-CoV-2) shallow star-like polytomies. For SARS-CoV-2 (prospective post-2022 holdout: training ≤31 December 2022, held-out clades with 10th-percentile tip date ≥2023.0), 4-gate breadth, depth, non-star, and sweep filters on Spike and Mpro (≥2,000 unique Spike CDSs, ≥4 median internal steps, ≤6% star fraction, ≤4 sweeps) combined with gene-specific 5-gate filters across seven additional genes (N, RdRp, NSP2, ORF3a, PLpro, NSP6, and M) yielded 94 independent clades across nine genes (8 each for Spike and Mpro, and 6–14 per additional gene; 283–18,072 unique CDSs per clade). For RSV-A/B, 16 modern disjoint monophyletic clades (8 RSV-A and 8 RSV-B; ≥100 unique CDSs in both F and G, ≤7 sweeps, ≤1 reversion) yielded 32 gene-clade benchmarks (100–187 unique CDSs per clade), whereas for HCV genotype 1a, greedy selection of sweep-checked parallel sub-clades (≥100 unique CDSs, ≤8 sweeps, ≤2 reversion or rise-and-fall sites outside E1/E2 HVR1) yielded 10 independent clades (3 E1/E2 and 7 NS3/4A; 100–139 unique CDSs per clade). Within each clade, codon and amino acid replacement frequencies were calculated strictly as proportions of unique deduplicated sense CDSs relative to the clade’s isolated marginal maximum-likelihood (mASR) ancestral root, masking problematic or indel-shifted columns and requiring at least 80 valid sense codons per site in RSV and HCV. Because all clades within a gene are phylogenetically disjoint, each lineage represents an independent post-root diversification trajectory; per-virus summary metrics were medians across the 13 lineages for H3N2 (Figure 3; on macro-mean NDCG@100(freq), OG NetamDASM is 0.245 vs. 0.234 for DCASM) and unweighted macro-means across clades for RSV, HCV, and SARS-CoV-2, with 95% confidence intervals estimated using a 2,000-replicate homologous site-cluster bootstrap (resampling alignment columns simultaneously across clades) and corroborated by paired Wilcoxon signed-rank tests across independent clades.

### DMS validation results

We pulled down deep mutational scanning (DMS) data for validation across four viral pathogens spanning thirteen independent experimental studies, together with longitudinal *in vivo* patient quasispecies sequencing in HCV. Every model was evaluated strictly on each assay’s exact wildtype sequence background at pure selection readout (*α* = 0, i.e., amino acid selection log-odds *φ* without neutral mutation-rate weighting), with zero wildtype amino acid mismatches verified against every assay construct prior to scoring.

For Influenza A/H3N2 haemagglutinin (HA), we evaluated four experimental phenotypes across two viral genetic backgrounds: pseudovirus MDCK-SIAT1 cell entry (*n* = 9, 044 mapped missense variants across 494 HA sites), acid/pH stability (*n* = 5, 288 variants across 459 sites), and human polyclonal sera escape (*n* = 5, 452 variants across 463 sites) in the A/Massachusetts/18/2022 (MA22) background (Yu et al., 2026); and whole-protein replication amino acid preference ratios (*n* = 10, 165 mapped variants across all 535 mapped H3 HA sites) in the A/Perth/16/2009 (Perth09) background (Lee et al., 2018).

For human respiratory syncytial virus (RSV-A) fusion glycoprotein (F), we used pseudovirus DMS of the RSV-A Long F ectodomain (GenBank accession AY911262, residues 26–529, 504 sites; Simonich et al., 2026), comprising 293T-TIM1 cell entry (*n* = 9, 296 variants), pooled human polyclonal sera escape (*n* = 8, 667 variants), and escape from five monoclonal antibodies: nirsevimab (*n* = 7, 887), clesrovimab (*n* = 8, 125), palivizumab (*n* = 7, 882), suptavumab (*n* = 7, 749), and RSM01 (*n* = 8, 162).

For hepatitis C virus (HCV) Genotype 1a, we used *in vitro* shotgun alanine/serine-scanning mutagenesis of the H77 (NC_004102) E1/E2 envelope heterodimer (551 sites; Gopal et al., 2017), evaluating conformational folding and broadly neutralising monoclonal antibody reactivity across AR4A, AR5A, and IGH526 (mean across the three conformational monoclonal antibodies). Because HCV lacks a full 19-amino acid saturation DMS dataset across structural and non-structural genes, we paired this with longitudinal within-host *in vivo* patient quasispecies sequencing data from chronic Genotype 1a infections (*n* = 3, 479 H77-matched single-nucleotide variants across E1, E2, NS3, and NS4A, comprising 2,332 nonsynonymous and 1,147 synonymous mutations; Tisthammer et al., 2022), evaluated via per-gene top-5% high-frequency quasispecies winner AUROC and mutation-normalised *in vivo* selection coefficients.

For SARS-CoV-2, we assembled standardised DMS benchmarks across four viral proteins, stratifying substitutions by minimum codon nucleotide distance (1-nt versus 2–3-nt) where full 19 amino acid saturation data were available. For the full-length Spike (S) glycoprotein, we used pseudovirus DMS across five variant backgrounds: Delta (B.1.617.2; *n* = 6, 903 cell-entry variants across 1,243 sites) and Omicron BA.1 (*n* = 7, 670 cell-entry variants across 1,244 sites; Dadonaite et al., 2023); Omicron BA.2 (*n* = 7, 618 cell-entry variants across 1,246 sites) and XBB.1.5 (*n* = 6, 811 cell-entry, 5,907 ACE2-binding, and 5,517 human polyclonal sera-escape variants across 1,235 sites; Dadonaite et al., 2024); and KP.3.1.1 (*n* = 7, 896 cell-entry, 6,249 ACE2-binding, and 6,494 adult polyclonal sera-escape variants across 1,228 sites; Dadonaite et al., 2025). We additionally evaluated yeast-display DMS of the Spike receptor-binding domain (RBD, residues 331–531, 201 sites) measuring ACE2 binding affinity and yeast surface expression across Wuhan-Hu-1, Delta, Omicron BA.1, and Omicron BA.2 (*n* = 3, 772–3, 819 variants per background; Starr et al., 2022a, 2022b). For the main protease (Mpro / nsp5, Wuhan-Hu-1, 306 sites), we used yeast-based catalytic activity (*n* = 5, 567 variants; Iketani et al., 2022) alongside FRET cleavage, yeast growth, and transcription-factor cleavage assays (*n* = 5, 705–5, 743 variants per replicate; Flynn et al., 2022). For the papain-like protease (PLpro / nsp3, Wuhan-Hu-1, 315 sites), we used catalytic FRET activity (*n* = 5, 932 variants; MaveDB urn:mavedb:00000672-a-1) and mClover3 protein abundance/stability (*n* = 5, 237 variants; MaveDB urn:mavedb:00000672-d-1; Wu et al., 2024). Finally, for the nucleocapsid protein (N, Wuhan-Hu-1, 419 sites), we used full-protein surface-expression-based folding fitness (SEBFF, *n* = 7, 876 missense variants; Keith et al., 2026).

For every DMS assay, predictive accuracy was quantified using pooled whole-protein Spearman rank correlation (*ρ*) and site-averaged intra-site Spearman correlation (computed across the 19 non-wildtype amino acids within each site), with 95% confidence intervals obtained via 2,000 homologous site-cluster bootstrap replicates and macro-averaged across assays within multi-trait composites inside each bootstrap replicate.

### DCASM methodology

We took the parent-child sequence pair DASM methodology from Matsen et al. (2026). Briefly: this takes sequence data for a given gene in a phylogeny and iteratively samples branches, taking directional parent→child pairs. The DASM model optimises a selection parameter *φ* for amino acid preferences within each site using a fixed mutation model to weight amino acid changes by their neutral probability of occurring before selection can act. The mutation probabilities, the selection parameter *φ* and the branch length are collectively fed into a likelihood function (Equations 1–5) to predict the evolution at every branch and this feeds back into a transformer based deep learning neural net to learn the *φ* parameters for each parent-child pair in the phylogeny.

1. Estimating synonymous selection as relative codon preferences for each amino acid with its own parameter psi (*ψ*) alongside the nonsynonymous *φ* selection parameter to account for the strong nucleotide level selection common in viruses.
2. Estimating mutation spectra from fourfold synonymous sites across the phylogeny, rather than using the Thrifty model for antibody maturation as implemented on antibody maturation modelling in Matsen et al. (2026). As many viruses have single stranded genomes and are under strong host mutational pressure with low fidelity viral polymerase enzymes, we investigate different levels of mutation model complexity, exploring directional 4×4 nucleotide matrices, and dinucleotide modifiers. We found overly complex models were non-identifiable, and pulled information from the selection component into the mutation component reducing accuracy on some tasks for influenza H3N2 (Supplementary Figure 16).
3. Adding dinucleotide specific mutation rate modifiers alongside the per nucleotide rate matrix, to further avoid confounding selection with mutational processes (e.g. to adjust for the strong mutation pressure against CpG sites).
4. Altering the selection parameter framework to adapt the model for the different evolutionary regime of viruses than antibodies. We found the netam wiggle activation function was evaluating logits against a fixed constant (*z* = 1) before overwriting the wildtype entry with 0. This assigned spurious positive selection to deleterious mutations even when the wildtype’s raw logit value was higher than the mutant. We anchored the parent’s wildtype codon to have a neutral selection *φ* = 0 value, by subtracting the parent’s raw logit before applying the tanh cap, forcing deleterious mutants to have negative selection parameters. We swapped the ×0.3 curtailment of positive selection coefficients, and capped both positive and negative selection coefficients at [*e*^−4^, *e*^+4^] ≈ [0.018, 54.6].
5. Differential branch weighting: terminal branches are known to be under weaker purifying selection. Unlike antibody maturation, the viral sequence space is dominated by evolutionary dead ends as intra host evolution trades off against transmissibility. By upweighting internal branches for selection inference, the training data is weighted towards more transmissible variants. Additionally, the weaker selection on terminal branches leaves a stronger signal for mutation biases.
6. An improved optimiser, the netam DASM paper on diverse antibody data used RMSprop, we upgraded that to AdamW for viral datasets to implement their model in comparisons, and further upgraded DCASM to Muon+MAGMA.
7. Marginal ancestral sequence reconstruction (mASR) of ancestral nodes. Unlike SHM where the parental sequence is always known, deep viral phylogenies contain uncertainty. For deeply sampled viruses with recent emergence, e.g. SARS-CoV-2 this is not such an issue, however for other viruses with lighter sampling and longer evolutionary histories, there can be much uncertainty in the tree. For branches with more than 9 mutations, we use mASR (GTR+F+G4 in IQ-TREE 2; Minh et al., 2020) to most accurately infer the ancestor. Without mASR we would have capped branches at 9 mutations to avoid parsimony mistakes on long branches. Under this methodology the branch space lost to each virus would vary. HCV takes the biggest hit from a ≤9 cap: dropping 23.7% (E1/E2) and 37.0% (NS3/4A) of training parent-child-pairs (PCPs) and discarding 76.0% and 85.2% of all observed codon mutations. H3N2 HA loses few branches but substantial mutational signal: h3_pre2015 loses only 3.23% of PCPs (661 branches), yet 23.60% of all codon mutations (11,931 / 50,562), and panha_pre2015 loses 7.68% of PCPs (2,078) = 40.37% of all codon mutations (38,940 / 96,451). RSV loses a modest tail: 0.44%–1.19% of PCPs (28–109 branches), corresponding to 3.8%–7.6% of codon mutations (and 123–819 branches differ in ancestral sequence vs. mASR).

We test the impact of each of these changes individually in an ablation study in Supplementary Figure 17. This shows how each addition contributes to the improved ranking of DCASM vs other methods, though with different importance across different tasks.

Matsen et al. use a complex model Thrifty for antibody somatic hypermutation trends. For viral inference we estimate mutation parameters directly from the phylogeny on a first pass before using those fixed mutation parameters to infer selection on a second pass to train DCASM’s model weights.

The instantaneous rate generator for each possible codon change is given by this equation. Each position in the codon has individual mutation 4×4 nucleotide probabilities exp(*t̂_b_Q*^(*τ*)^).

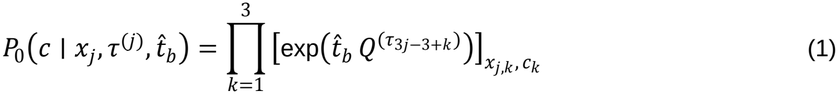

We estimate nonsynonymous selection for each amino acid change using the *φ* parameter which passes through equation 2. *W* is the maximum value of selection any mutation can have to avoid extreme impacts on the gradient descent, we cap the log selection differences at 4, finding no parameter estimate hits that cap across HCV, RSV or H3N2.

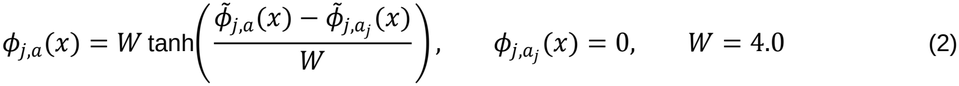

Synonymous selection is strictly applied within amino acids not across them in DCASM’s current implementation. The *ψ* parameter dictates preferences within sites for certain codons; it follows the same WT-anchored tanh-bounded exponential gauge as amino acid level selection *φ*:

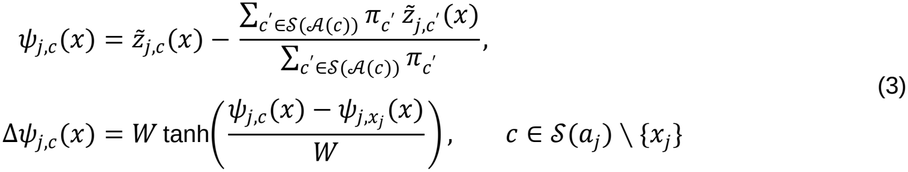

The full nonsynonymous codon probability at each branch is given by multiplying the mutation probabilities *P*_0_ with the exponential of *φ* (with stability floor *ε* = 10^−5^ and simplex mass capping on extreme branches):

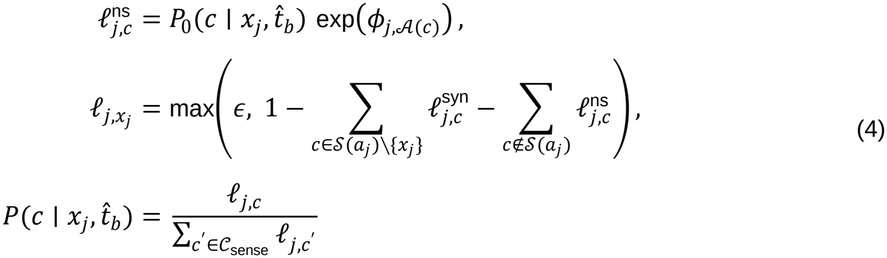

With synonymous codon transition probabilities calculated across sites similarly with a seq_rate_conserving parameter which re-scales each site’s unnormalised weight by the sequence-wide ratio of neutral to weighted synonymous flux so total branch synonymous flux is conserved:

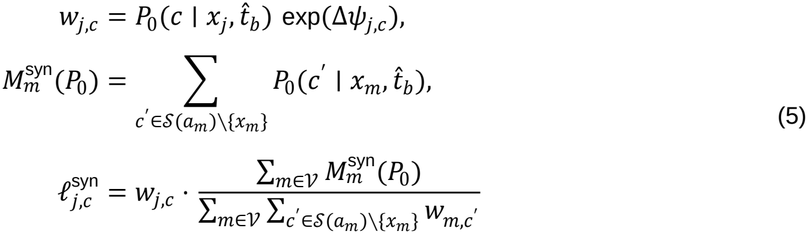

We add I-E-W branch weights which downweight the data for selection in the tips of the phylogeny and upweight mutation parameter inference there. *w* is the weight given to the information from that branch in each mutation or selection inference, *k_b_* is the number of downstream branches from that branch, *n_b_* is the codon mutation count on branch *b*, and I_sat_(*n_b_*) is a saturation penalty equal to 1.0 for *n_b_* < 10 and 0.20 (IAV, RSV, SARS-CoV-2) or 0.25 (HCV) for long branches (*n_b_* ≥ 10).

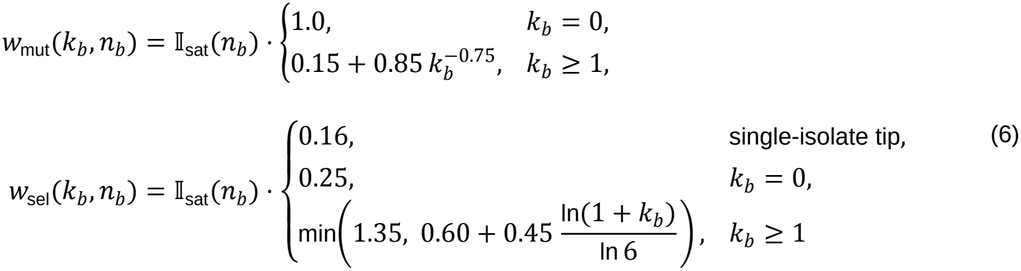

### Optimiser use

We replaced the RMSprop optimiser of Matsen et al. (2026) with the Muon optimiser and MAGMA (Keller 2024; Joo et al., 2026) to improve training speed and optimisation as they were found to cause faster convergence with reduced loss.

### Test train splits

We selected validation lineages for evolutionary forecasting such that they were always phylogenetically separated from training data with no opportunity for data leakage. Each lineage had to be A) monophyletic B) have more than 60 amino acid replacements circulating C) free of multiple stacked selective sweeps which could cause spurious allele descendent frequencies. We also required statistical power so that we had at least 3 variants classified as top frequency “winners” from each clade to test identification of the fittest variants.

For every dataset all branches belonging to held out forecasting validation lineages were removed from the phylogeny prior to marginal ancestral state reconstruction, neutral mutation clock estimation, and fitting by any model we tested including HyPhy and the deep learning approaches, guaranteeing zero leakage. Likewise, model selection validation splits for machine learning approaches were partitioned by monophyletic subtrees rather than random branches preventing any parent child pair having pseudo replication across splits.

Influenza H3N2 HA had a strict 2015 cut off for training data to allow comparisons with HA-80 of Lytras et al. (2026). This left 29,660 deduplicated pre-2015 tips (1968–2014) with 21,687 branches (8,750 internal, 12,937 terminal), partitioned clade-disjointly into 20,271 training (8,137 internal) and 1,416 early-stopping validation (613 internal).

For HCV (E1/E2 & NS3/4A) genes and RSV (F and G genes) were split with ≥100 unique CDSs per forecasting validation clade; producing 16 RSV clades across both F and G (for 32 gene-clade benchmarks) and 10 HCV 1a clades across E1/E2 and NS3/4A.

For SARS-CoV-2, a strict prospective cutoff of 31 December 2022 was enforced for training so that all 2023–2026 clades (10th-percentile tip date ≥2023.0) remained strictly future. Across nine genes, the 338,403 branches were partitioned clade-disjointly into 241,721 training branches (162,846 internal, 78,875 terminal), 41,387 early-stopping validation branches (27,937 internal), and 55,295 held-out forecasting clade branches. Applying 4-gate breadth, depth, non-star, and sweep filters to Spike and Mpro (≥2,000 unique Spike CDSs, ≥4 median internal steps, ≤6% star-polytomy fraction, ≤4 stacked sweeps) together with gene-specific 5-gate filters across seven additional genes (N, RdRp, NSP2, ORF3a, PLpro, NSP6, and M) yielded 94 independent post-2022 forecasting clades (8 each for Spike and Mpro, and 6–14 per additional gene; 283–18,072 unique CDSs per clade).

### HyPhy 3 Forecast methodology

Codon mutation:selection models have been historically powerful tools for understanding the molecular basis of adaptation and understanding protein function. We here extend this framework to model forward looking future evolutionary trajectories alongside historical selection patterns.

We build upon three key functions in the HyPhy framework: FEL-SRV which gives each site a selection regime and allows synonymous rate variation across sites; G-S-PRIME (Kim et al. 2026) which uses amino acid biochemical properties to characterise the scale and likelihood of changes and MSS (Verdonk et al. 2026) which allows codon level selection alongside rate variation. We extend the historic looking model with three novel additions 1) an AncAA functionality which looks at which amino acids were used at each site across ancestral sequence nodes, enriched vs neutral mutation expectations 2) the internal-external branch weighting we introduced with DCASM which weights branches by the number of downstream branches to downweight terminal branches with weaker selection and upweight putatively fitter branches with more downstream sequences 3) upweighting ancestral sequences which show longer evolutionary residence time. Collectively these features are used to populate an *L* × 20 forecasting output for all 20 amino acids across *L* sites and an *L* × 61 matrix to forecast codon transition probabilities. The recent HyPhy3 package (Pond et al. 2026) allows these models to be rapidly fit to large datasets. Collectively we term this method HyPhy3 Forecast.

Additionally, to avoid the problem that small viral phylogenies often explore very little of codon space at many sites we add an alternative implementation called HyPhy3-DeMaSk which uses the 20×20 directional empirical DMS substitution matrix inside the same 61×61 codon CTMC generator alongside FEL-SRV, S-PRIME, SynREVCodon, and AncAA modulating their probabilities inversely by site tolerance.

### HyPhy 3 Forecast Methodology (Native C++20 hyphy3-forecast v0.1.0)

Our deterministic Whole-Tree [I-E-W] HyPhy 3 Forecast implementation mirrors ForecastAnalyzer (native C++20 hyphy3-forecast v0.1.0) across all training parent–child branches using the same coalescent branch weights as DCASM (Equation 6) under three physicochemical property axes (--property-set 3PROP), global 67-pair synonymous rate multipliers (--syn-model SynREVCodon), residence-time ancestral weighting (--ancestral-weighting residence_time), and large-tree skeleton compression (--mode auto). From training alignments, stop-excluded fixed-point iteration yields symmetric 9-parameter GTR + CF3×4 equilibrium frequencies *π*_CF3×4_(*u*) (200 steps, < 10^−14^ tolerance) and exchangeabilities *r*_GTR_(*b_u_*, *b_v_*) defining reversible *Q*^(0)^ over the 61 sense codons 𝒮 in Equation (7). Above 1,500 lossless contracted taxa (*ε*_bl_ = max(2 × 10^−6^, 0.05/(3*L*))), mode=auto collapses monomorphic descendant subtrees into weighted skeleton edges preserving exact branch-level codon residence times *T_j,u_* and observed counts (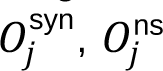; verified against full tree calculations with exact generator parity *r* = 1.000000, max |Δ ln *P*| ≤ 0.0025). Parent-codon residence times define neutral substitution opportunities in Equation (8), yielding site rate 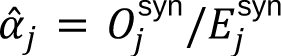 and regularized site ω^_eff,*j*_ relative to global baseline rate *ω*_0_ in Equation (9). Across standardized hydropathy, *pI*, and residue volume *z_k_* ∈ ℝ^20^ (Kim et al., 2026), property exchangeabilities 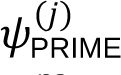 (Equation (10)) are shrunk toward (λ^_global_, *ω*_0_) under total site nonsynonymous count 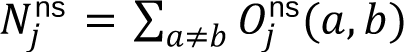 and penalty *γ* = 0.5 to solve λ^*_j_* and β^*_j_* (Equation (11)). Global 67-pair synonymous multipliers Θ*_p_* (*λ*_syn_ = 0.5; Verdonk et al., 2026) satisfy Equation (12) under ∑*_p_ w_p_*Θ*_p_* = 1, enabled across all main benchmarks (with Θ*_p_* ≡ 1 available under --syn-model None as the unpenalized CLI default on short-term viral trees).

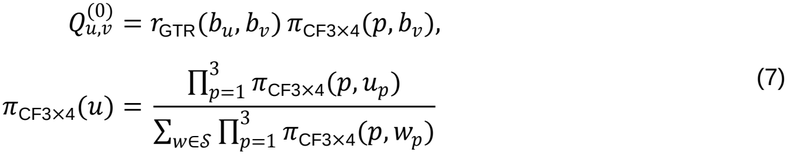

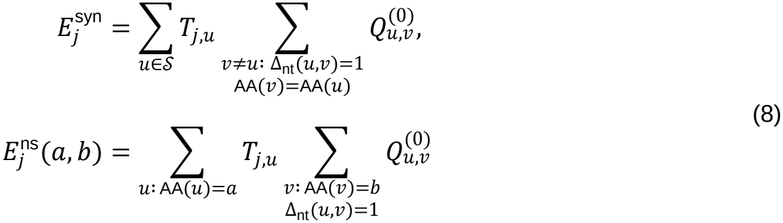

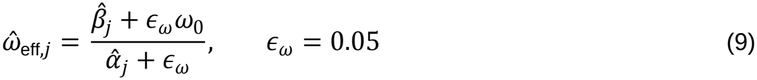

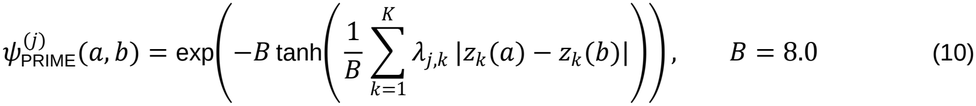

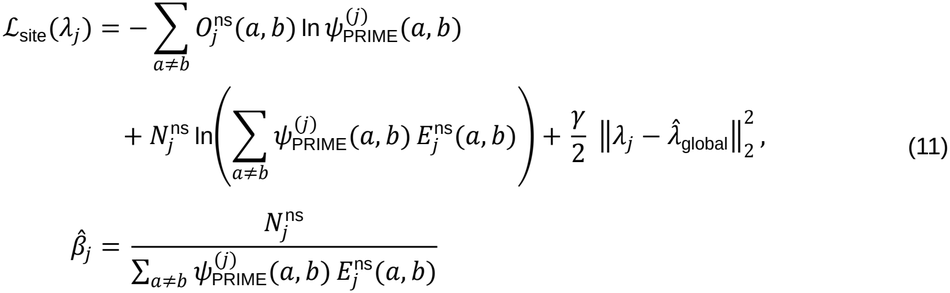

Division-free Inside–Outside message passing averages internal-node codon posteriors weighted by incident branch durations 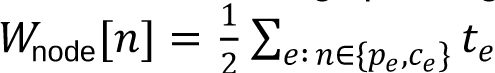 to avoid surveillance-comb skew, yielding ancestral occupancies 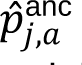 and Halpern–Bruno stationary tilt *φ_j_*_,*a*_ at *c*_0_ = 0.05 and *η* = 0.5 (Equation (13)). Combining all terms yields detailed-balance 61 × 61 generator *Q*^(*j*)^ (*ε_r_* = 0.02, Equation (14)), propagated by Poisson uniformization 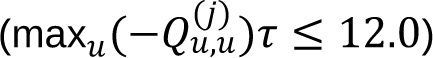 or self-adjoint eigendecomposition to emit DMS scores and horizon probabilities alongside diagnostic HyPhy3-DeMaSk using leave-influenza-out DeMaSk priors (Munro and Singh, 2020; Equation (15)).

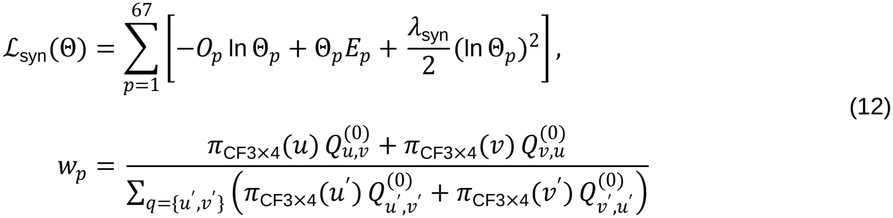

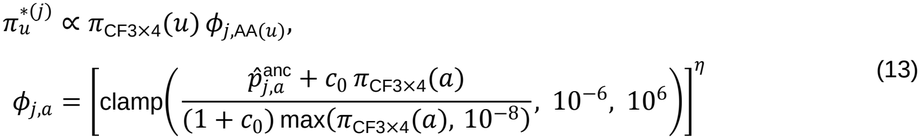

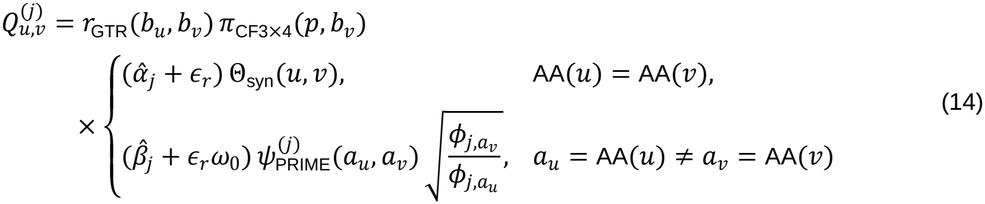

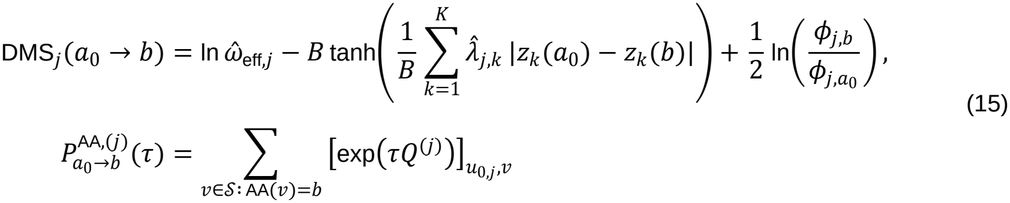

### George Box Null Ladder: Neutral MGTR, HistAA, and MGTR3×4 × HistAA

To benchmark selection complexity under identical reversible GTR + CF3×4 clocks and clade neutral horizons *t̂*, we constructed three nested null baselines. Neutral MGTR propagates *Q*^(0)^ at 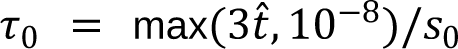 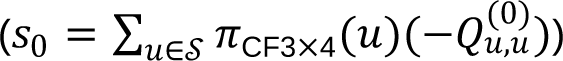. Empirical HistAA smooths raw tip amino acid frequencies toward CF3×4 (*c*_0_ = 0.05) uniformly across synonymous codons, whereas tip-frequency scaling (MGTR3×4 × HistAA, labelled “+ Tip frequency” in Figure 6) substitutes tip frequencies into Equation (13) at *η* = 1.0 (*α_j_* = *β_j_* = 1, *ψ* ≡ 1). Replacing *t̂* with a single fixed per-virus median horizon *t*_fixed_ (H3N2 0.00378, RSV 0.00366, HCV 0.00652, SARS-CoV-2 0.00160) tests invariance to test-clade divergence. Conditional AUROC lifts remain virtually identical under *t*_fixed_ (0.743 H3N2, 0.708 RSV, 0.759 HCV, 0.833 SARS-CoV-2; +0.042 to +0.116), ruling out test-horizon leakage.

Across all 149 gate-clean clades, observed winners (*obs* > 0) are stratified at training-tip thresholds {1, 2, 5, 10}, with uncertainty assessed via 2,000 site bootstraps alongside collapsed clade-cluster bootstraps (*n* = 16 RSV, *n* = 21 SARS-CoV-2).

### Streamlined Evaluation Rubric, Seen/Unseen Stratification, and Bootstrapping

Every held-out clade is evaluated on the complete non-root nonsynonymous sense-codon grid (Δ*_nt_* ∈ {1, 2, 3}) anchored at the clade’s founder sequence and clade-specific neutral MLE horizon *t̂* (t_hat_m4_mle). For Endpoint 2 spread, Clade Winners are defined by the strict 95th percentile of observed clade frequencies (winners_labels) both over all observed NS variants (*count* ≥ 1) and above the sample-size-adjusted circulation floor *c*_min_(*N*) = max(2, ⌈5 × 10^−4^*N*⌉), alongside marginalized (*site*, *aa*) probabilities. Per-model leaderboard summaries (Supplementary Figures 12–14) report per-seed mean AUROCs across independent training seeds, whereas Figure 6a and Supplementary Table 4 evaluate the 7-seed probability-averaged DCASM ensemble (0.824 vs. 0.821 on SARS-CoV-2 and 0.697 vs. 0.692 on HCV 1a).

For the Historically Seen vs. Unseen stratification, every candidate (*j*, *v*) is partitioned by whether *AA*(*v*) occurred ≥ 1 time at valid alignment column *j* in train_tips.fasta (Seen) or 0 times (Unseen), keeping whole-clade winner labels fixed rather than re-thresholding within strata. Conditional nonsynonymous log-likelihood gain Δ*LL_NS_* is normalized over non-root nonsynonymous sense codons per site and averaged by observed substitution counts across variants, overall and within each stratum. All virus-level 95% confidence intervals and paired differences (HyPhy 3 Forecast minus MGTR3×4 × HistAA) are computed from 2,000 stratified site-cluster bootstrap replicates resampling valid alignment columns with replacement per corpus.

### Implementation of other models

Unless noted otherwise, all comparator models were trained or constructed strictly on the same leakage-free, clade-disjoint training splits and alignments as DCASM, with the exception of the prebuilt HA-80 fine-tuned model (and zero-shot UniRef50 ESM-2 650M; external experimental priors used by DeMaSk, Haddox ’26 Viral-DASM, and the DMS Logistic GLM are specified below).

### netam DASM implementation

The optimiser RMSprop was replaced with AdamW as we found RMSprop severely degraded performance on viral data, we also downsized to 419,732 parameters (fewer than DCASM due to the lack of codon embedding and synonymous head). We restricted our other viral adaptations to the DCASM implementation, namely not using mASR or a synonymous selection head. The WT fitness=0 wiggle function was not provided, retaining Matsen et al.’s original wiggle function with post-hoc wildtype zeroing. We used a GTR+F mutation matrix estimated from all sites (model M0 from Figure 2), and all branches were used with equal weighting (i.e. not using internal only or the I-E-W framework). The only branches excluded were those from the test and validation data. Branches longer than 9 mutations were included without mASR performed, using parsimony only (7 seeds on IAV, RSV, HCV, and SARS-CoV-2 Spike/Mpro; 3 seeds on the remaining 7 SARS-CoV-2 genes).

### HA-80

Prebuilt ESM-2 650M fine-tuned on pre-2015 pan-subtype influenza HA sequences (80% identity-clustered) and scored via masked-marginal amino acid log-odds on the assay or clade-root sequence, with no neutral clock or synonymous head.

### ESM-2 650M

Zero-shot ESM-2 650M (Lin et al., 2023; facebook/esm2_t33_650M_UR50D; 33 layers, 652M parameters, UniRef50) scored identically via masked-marginal amino acid log-odds without fine-tuning, neutral clock, or synonymous resolution.

### antiGen

Exact replicate of Specht et al.’s (2026) 2-layer amino acid Transformer (*d* = 128, 4 heads, *FFN* = 512; ∼473–490k parameters) trained from scratch with Adam (*lr* = 10^−4^) under their sequence-wide non-wildtype multinomial loss on identical clade-disjoint training branches, without neutral clock deconvolution (*P*_0_) or a synonymous head (7 seeds on IAV, RSV, HCV, and SARS-CoV-2 Spike/Mpro/N/PLpro; 3 seeds on the remaining 5 SARS-CoV-2 genes).

### GEMME

Epistatic evolutionary-tree amino acid model (Laine et al., 2019) run on each virus’s training MSA with *trace* = 1.0 (removing conservation/structural weighting), using global raw scores (0.0 imputed at gapped columns) and no synonymous resolution.

### ESCOTT

PRESCOTT v1.5.1 (Tekpinar et al., 2025) on the same training MSAs, weighting GEMME predictions by JET2 conservation/structural trace using global raw scores (0.0 at gapped columns); amino acid-only.

### DeMaSk

Exact Munro & Singh (2020) linear homolog-profile model combining site Shannon entropy, variant log-frequency, and a directional DMS substitution matrix using published linear weights; amino acid-only. Rather than querying an external database that could leak held-out lineages, query-specific homolog profiles (up to 500 diverse sequences at ≥20% identity, ≤10% gaps, 95% identity reweighting) were built strictly from deduplicated translated sequences in each virus’s training split. For the external directional substitution matrix, non-influenza viruses used the official 18-protein DMS matrix, whereas IAV used a strict leave-influenza-out 16-protein matrix (89,200 variants, excluding both influenza HA and NP DMS datasets) to prevent target-protein leakage.

### EVEscape

Exact PyTorch re-implementation of Thadani et al. (2023) combining a 3-seed EVE Bayesian VAE (hidden sizes 2000–1000–300, *z* = 50, *θ* = 0.01) trained on the training MSAs with negated multimer sidechain Weighted Contact Number (−*WCN*) from reference PDB structures and hydrophobicity/charge dissimilarity via log-logistic aggregation (*τ* = 1, 1, 2); amino acid-only without *P*_0_.

### Łuksza & Lässig ’14

Sequence-only H3N2 HA antigenic model combining an exponential cross-immunity kernel (*D*_0_ = 14) over the 49 canonical HA1 epitope sites against pre-cutoff internal training backgrounds with a fixed purifying penalty (−0.50) at non-epitope sites; amino acid-only.

### DMS Logistic GLM

Standardized L2-regularized binomial logistic regression (*C* = 1.0) trained via 13-fold leave-one-clade-out cross-validation to predict H3N2 emergence and winners purely from the four experimental DMS traits (MA22 cell entry, pH stability, sera escape; Perth09 preference ratio) plus missingness indicators, without *P*_0_ or synonymous resolution.

### Haddox ’26 Viral-DASM

Re-implementation of the whichmut competing-exponential 5-layer amino acid Transformer (*d* = 64, 8 heads, ∼293k parameters, pre-norm GELU; 7 seeds on Spike, Mpro, and PLpro, and 3 seeds on the remaining 6 genes) trained on subsampled 1-nt-only raw UShER parsimony branches (≤4 mutations; no mASR, I-E-W weighting, branch-length model, or synonymous head) with Haddox et al.’s external per-era 3-mer and RNA-pairing neutral rate tables; receives zero gradient on multi-nucleotide transitions.

### Confidence intervals

Confidence intervals are generated by 2,000 replicates of homologous site-cluster bootstraps across all primary benchmarks (1,000 replicates in the Supplementary Figure 7 downsampling curves).

## Supplementary Figures

**Supplementary Figure 1.**
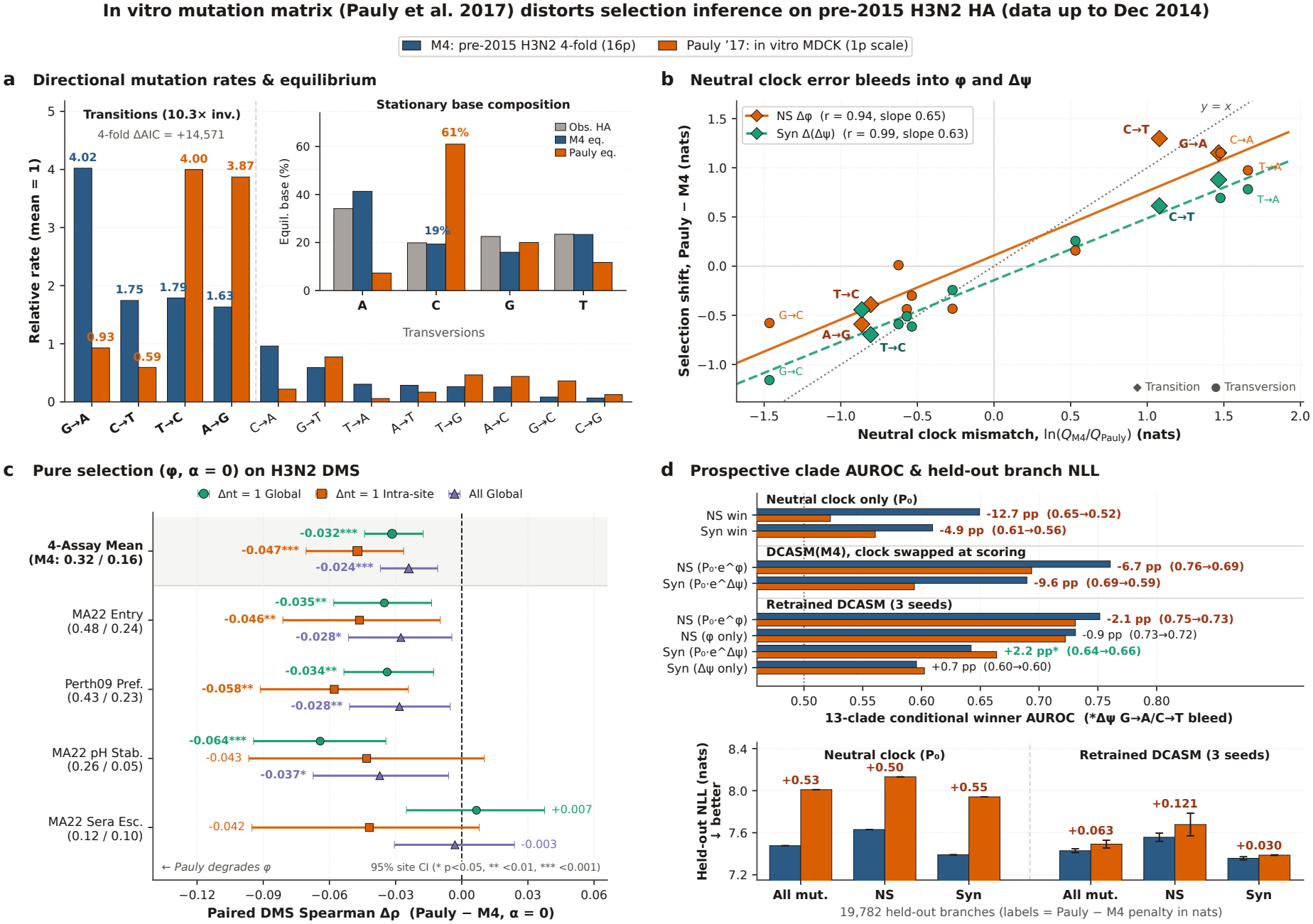
The *in vitro* influenza mutation matrix (Pauly et al. 2017) distorts learned selection heads and degrades downstream inference on pre-2015 H3N2 HA (data up to Dec 2014). (a) Normalized 12-class directional rates for pre-2015 H3N2 fourfold sites (M4, 20,271 training branches) vs. Pauly ’17 (*in vitro* MDCK): Pauly ’17 inverts transition polarity (G→A/A→G = 0.24× vs. 2.46×; C→T/T→C = 0.15× vs. 0.98×), implying an unbiological 61% C stationary equilibrium (inset; observed HA 19.9% C; ΔAIC = +14,571 across 14,145 fourfold substitutions). (b) Retraining DCASM (3 seeds) under Pauly ’17 forces the neutral mismatch linearly into both selection heads across all 12 nucleotide classes (Δ*ψ*: r=0.987, p=3.1×10^-9^; *φ*: r=0.939,p=5.8×10^-6^). (c) Pure selection (*φ*, *α*=0) degrades across four H3N2 HA DMS assays (2,000-site bootstrap 95% CIs; 4-assay mean Δnt = 1: −0.032*** global, −0.047*** [−30.5%] intra-site; all variants −0.024***). (d) Head-to-head M4 ⋆ vs. Pauly ’17 13-clade conditional winner AUROC (top: neutral P_0_ NS −12.7 pp, clock-swapped DCASM NS −6.7 pp / Syn −9.6 pp, retrained DCASM NS −2.1 pp; *Syn +2.2 pp reflects G→A/C→T bleed into Δ*ψ*) and 19,782-branch held-out NLL (bottom: worse under Pauly ’17 both neutrally [+0.50–0.55 nats] and after retraining [+0.030–0.121 nats]).

**Supplementary Figure 2.**
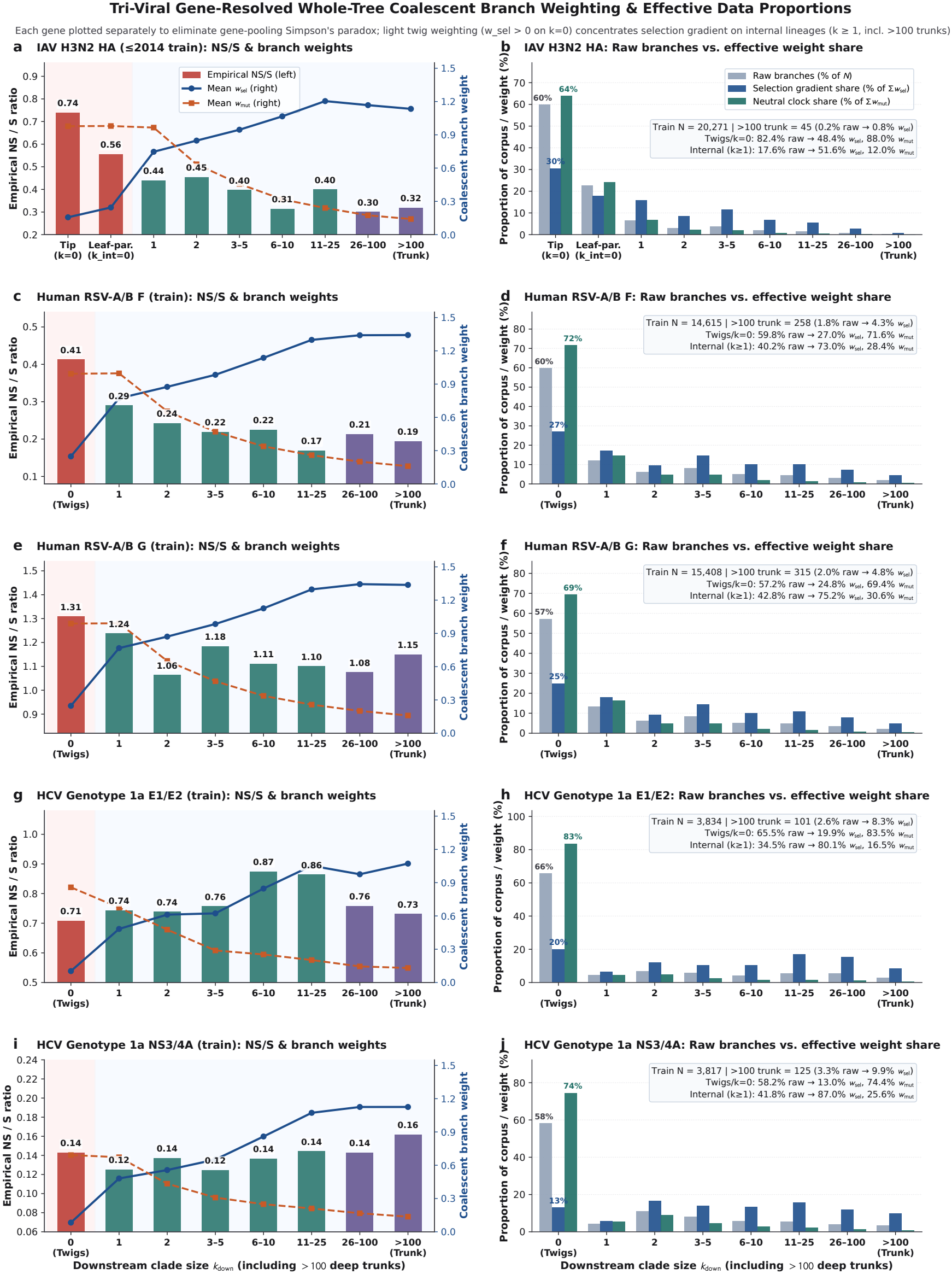
Left side column: NS/S ratio on branches with different numbers of downstream branches in the phylogeny, weight i-e-w gives to each category for mutation/ selection given by red/blue lines. **Right side column:** number of branches and cumulative model weighting given to each category

**Supplementary Figure 3.**
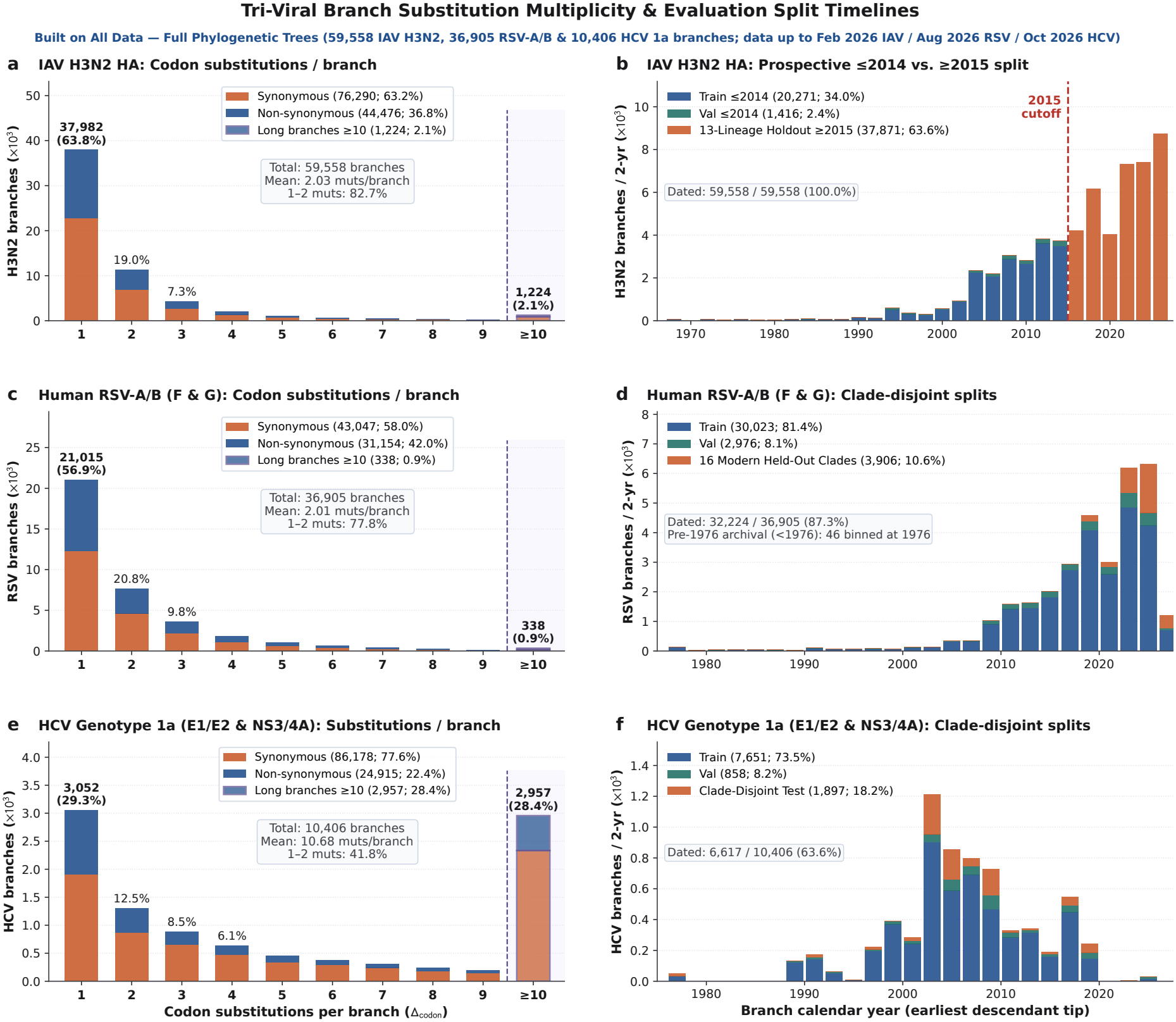
Substitutions per branch for each virus (left side). Branches per two year bin and test/train/validation splits for each year (right side).

**Supplementary Figure 4.**
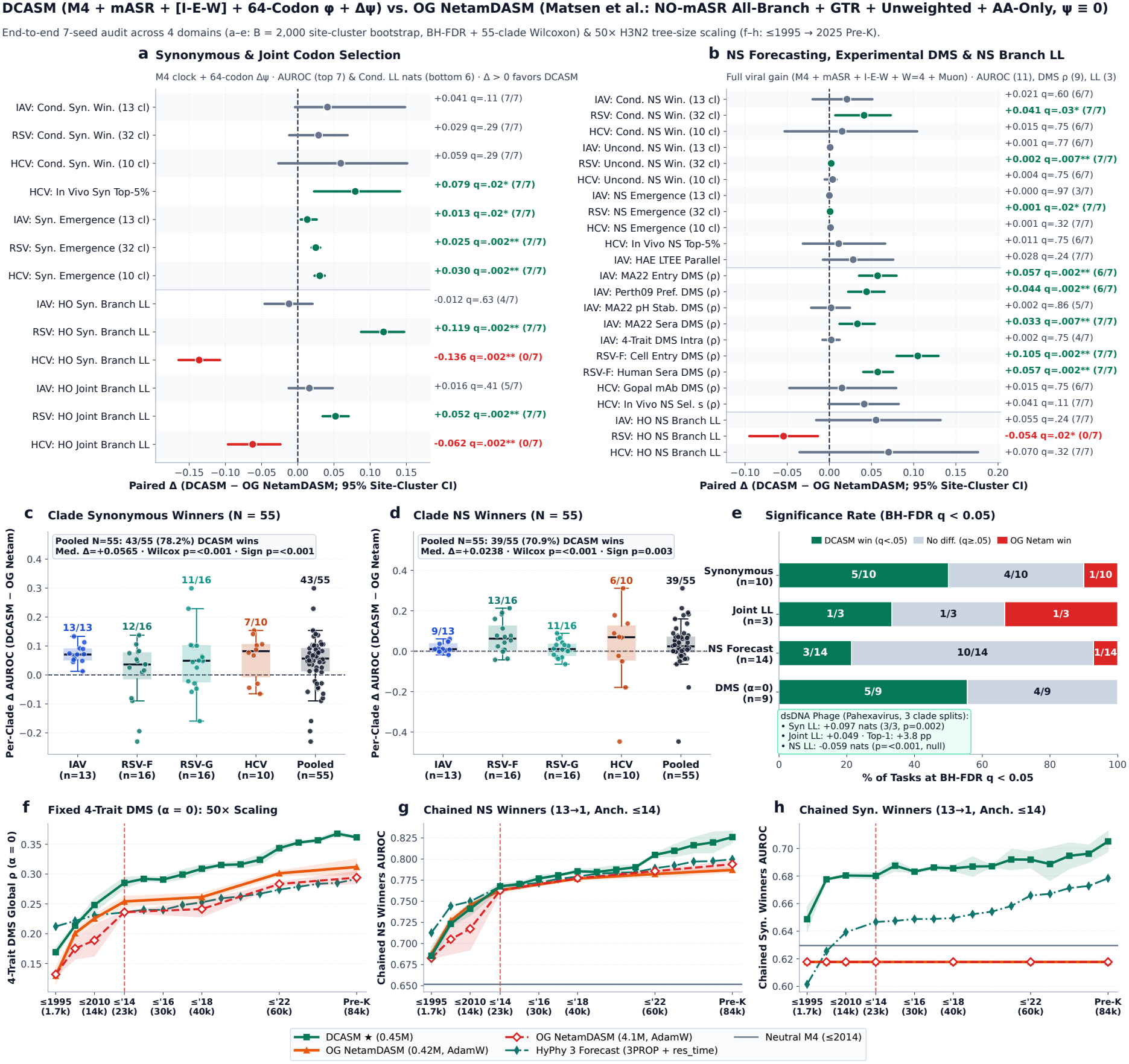
Our OG netam DASM implementation (with AdamW) vs DCASM and HyPhy3 forecast across different downsampling regimes and performance assays for influenza A H3N2 HA, RSV and HCV **A** synonymous selection and likelihood **B** nonsynonymous forecasting, DMS prediction, H3N2 HAE long-term experimental evolution parallel mutations (de Rooij et al., 2026), and branch likelihood. **C** synonymous winners across species. **C-D** per clade win rates for each lineage **F-H** Influenza downsampling relative performance. HCV clade-winner AUROCs in panel a (0.627 vs. 0.568, Δ = +0.059 on synonymous winners) are computed on deduplicated clade tip relative frequencies using matched internal-branch checkpoints, whereas Supplementary Figures 12h and 17 (0.637 vs. 0.555, Δ = +0.082) rank variants by phylogenetic descendant counts under the canonical benchmark rubric.

**Supplementary Figure 5.**
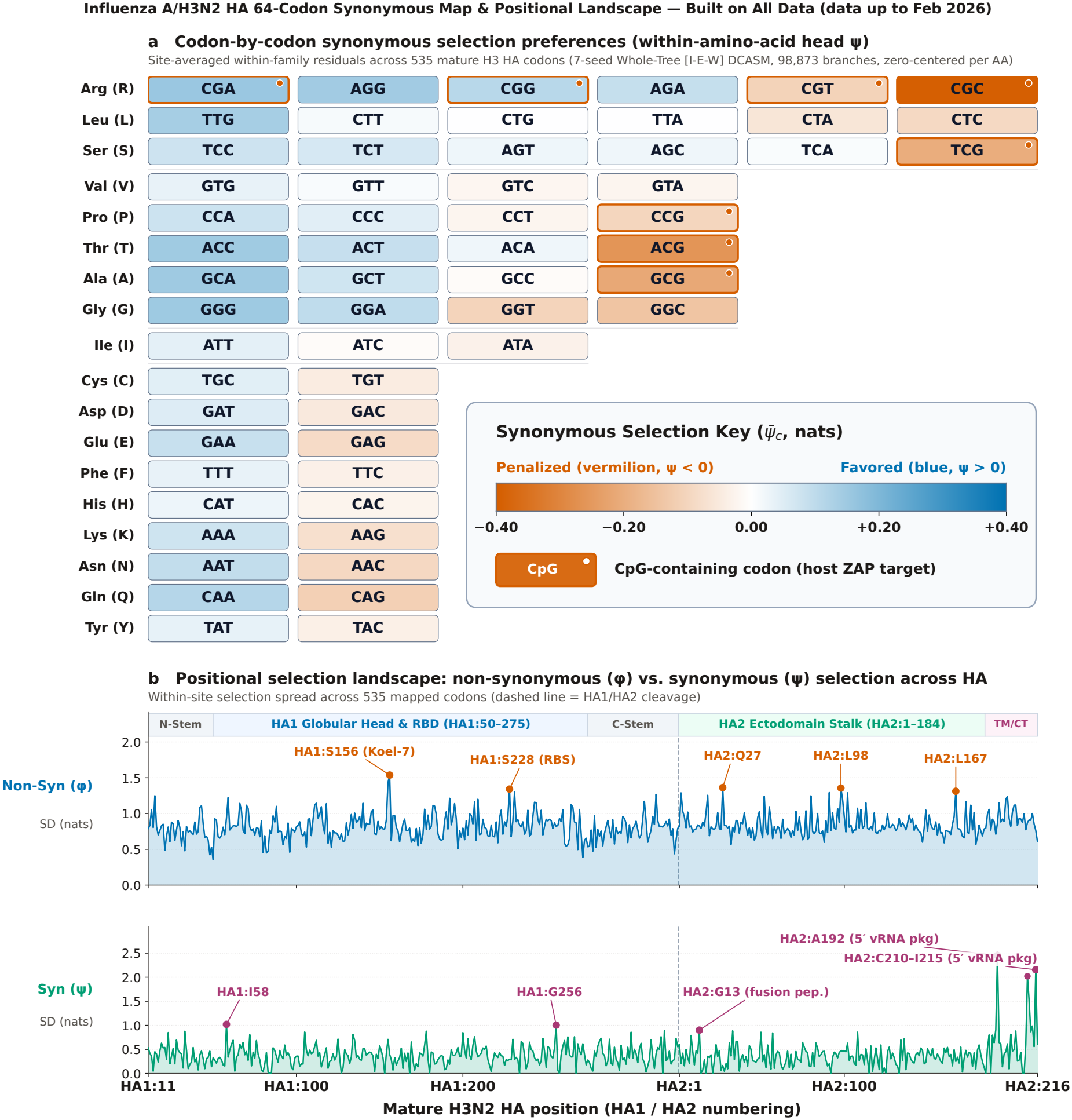
Synonymous selection map of H3N2 influenza HA protein. CpG containing codons show consistently strong negative selection. Panel B) a selection map across the protein, showing the intensity of selection without background being considered. Nonsynonymous above synonymous bottom. The terminal region of HA shows the strongest synonymous signal, this region is associated with packaging (Watanabe et al., 2003).

**Supplementary Figure 6.**
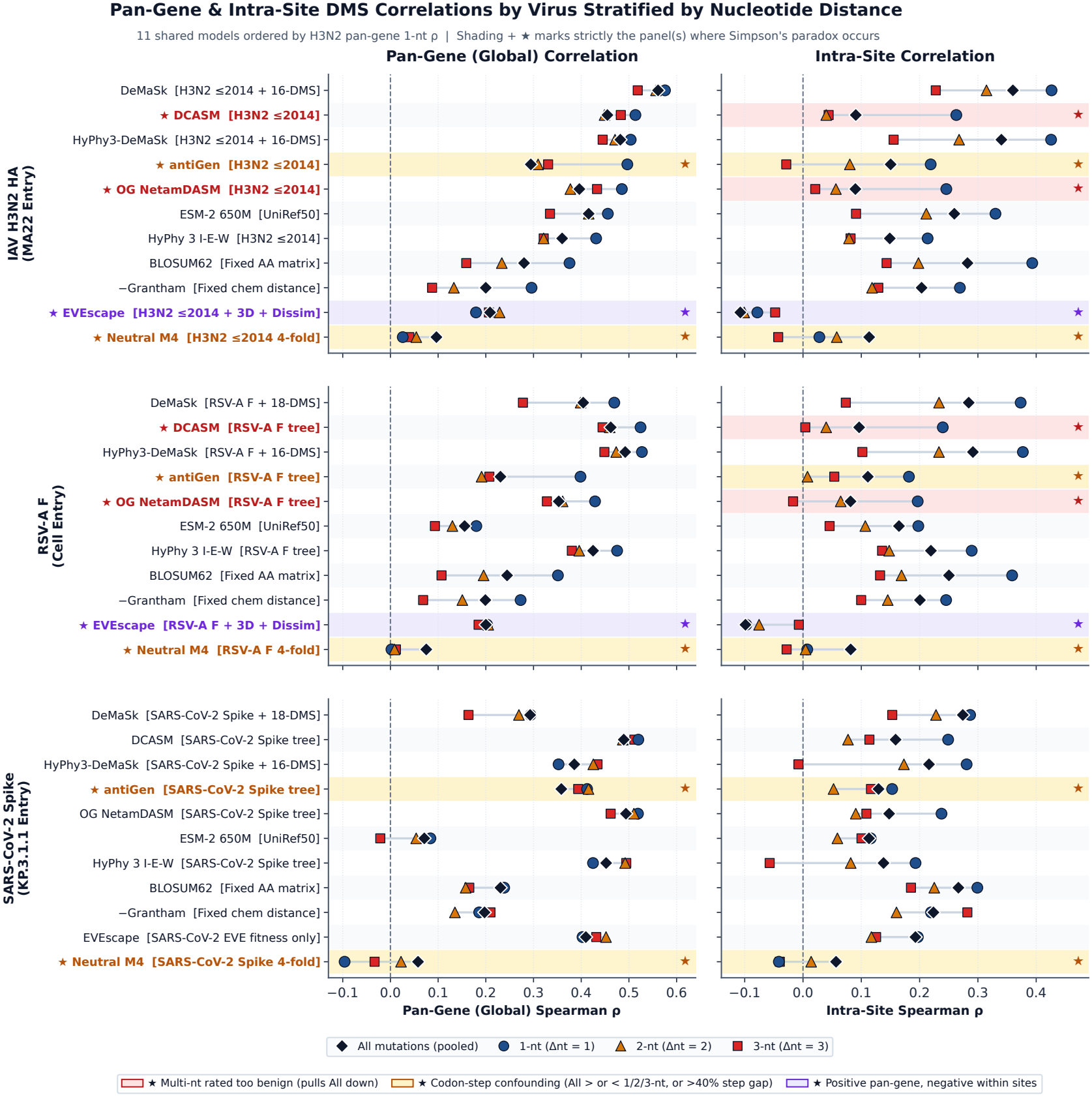
An investigation of DMS correlations across codons’ nucleotide distance strata cell entry for H3N2(top), RSV (middle) and SARS-CoV-2 (bottom). Aggregation across distances and sites can cause statistical aberrations, with Simpson’s paradox visible with Evescape, where between site correlation is around 0.2, but within site rankings of different amino acids show negative correlations for H3N2 and RSV. antiGen’s across-site-aggregated DMS correlations are higher for each codon distance than they are once they are aggregated across all 19 non-reference amino acid replacements across all Δnt 1,2 and 3 for H3N2 and SARS-CoV-2.

**Supplementary Figure 7.**
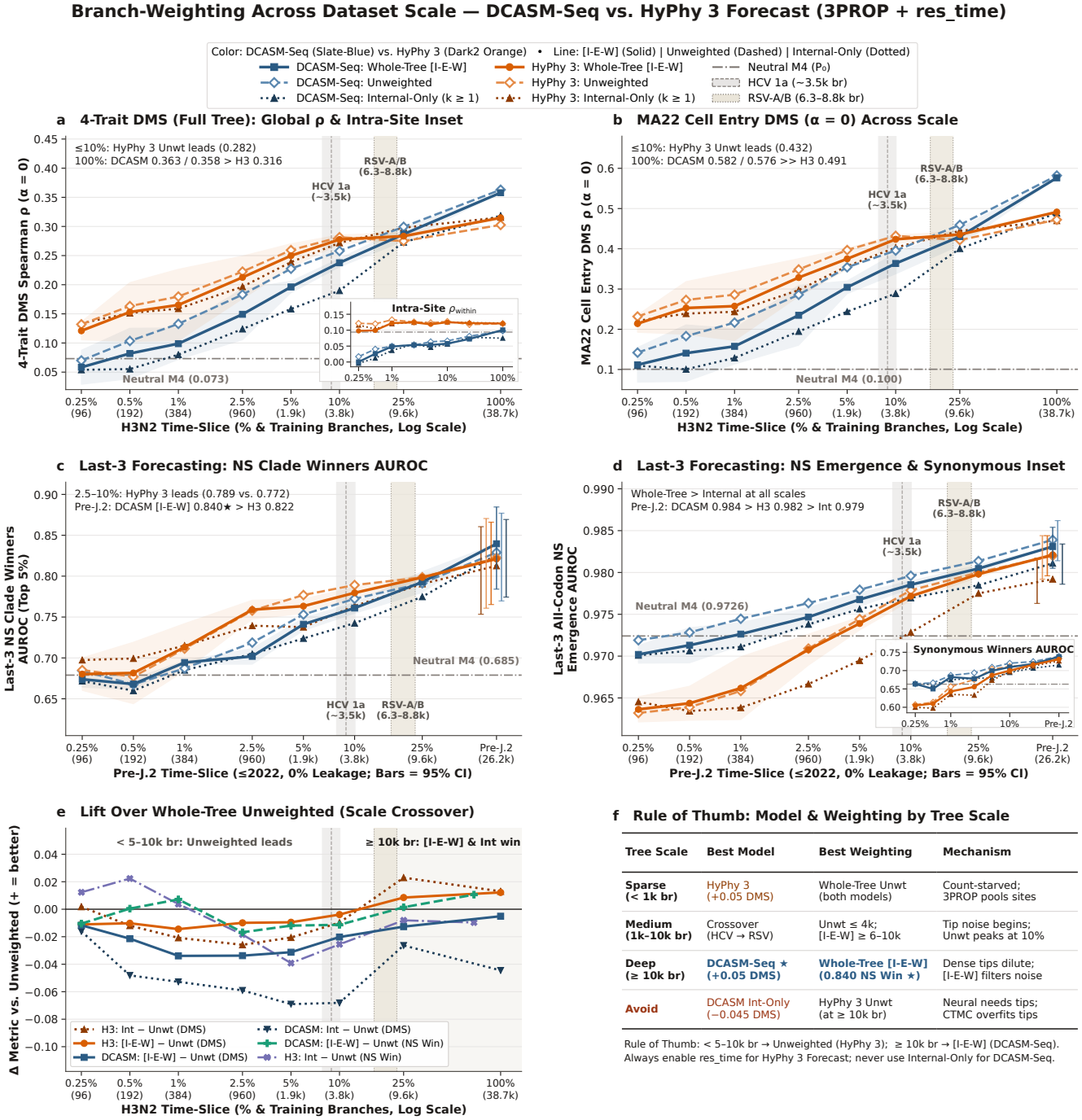
Principled temporal downsampling across dataset scales to explore branch-weighting strategies and minimum data requirements for DCASM-Seq versus HyPhy 3 Forecast. Contiguous H3N2 time-slices are scaled from 0.25% (96 branches) up to the full tree (38.7k clade-disjoint training branches from the 54,239-branch H3N2 mASR alignment subset for DMS and 26.2k pre-2022 branches for leak-free forecasting, distinct from the 98,873-branch full 1968–2026 UShER tree in Figure 5), comparing Whole-Tree internal-external weighting ([I-E-W], solid), Whole-Tree Unweighted (dashed), and Internal-Only (*k* ≥ 1, dotted) against the neutral M4 clock (*P*_0_, dash-dot), with shaded vertical bands marking the equivalent training scales of HCV 1a (∼3.5k branches) and RSV-A/B (6.3–8.8k branches). a) Four-trait H3N2 experimental DMS global Spearman *ρ* (*α* = 0), with 19-AA intra-site *ρ_wit_*_ℎ*in*_ inset; HyPhy 3 Unweighted leads in sparse trees (≤ 3.8*k* branches) before dropping at 25% (9.6k branches) due to tip-noise inflation, where DCASM and tip-downweighted HyPhy 3 overtake it. b) Full MA22 cell-entry DMS correlation (*α* = 0) across the same tree-depth slices, showing a matching crossover around 9.6k branches before DCASM pulls clear at full scale (0.582 Unweighted and 0.576 [I-E-W] vs 0.491 for HyPhy 3 [I-E-W]). c) Leak-free forecasting of nonsynonymous Clade Winners (top-5% AUROC) across the final three lineages (J.2, J.2.4, K; trained on contiguous pre-J.2 slices ≤ 2022, with 1,000-replicate 95% site-bootstrap CIs on final points); HyPhy 3 Forecast leads across sparse-to-medium regimes (1k–3.8k branches), whereas DCASM [I-E-W] leads at full depth (0.840 vs 0.822 for HyPhy 3 Unweighted). d) Leak-free all-codon nonsynonymous emergence AUROC with synonymous Clade Winners AUROC inset; retaining whole-tree tip information outperforms Internal-Only at every dataset size for both models, and dropping tips notably degrades DCASM synonymous forecasting. e) Performance lift of [I-E-W] and Internal-Only relative to Whole-Tree Unweighted across 4-trait DMS and last-3 NS winners, showing that Whole-Tree Unweighted leads below ∼5k–10k branches (where sparse counts make every tip informative), whereas tip-downweighting pays off in deep trees (≥ 10*k* branches) by filtering transient tip noise. f) Practical rule-of-thumb summary mapping tree scale to model choice, branch-weighting strategy, and biological mechanism, flagging Internal-Only training on DCASM-Seq as an anti-pattern across all scales.

**Supplementary Figure 8.**
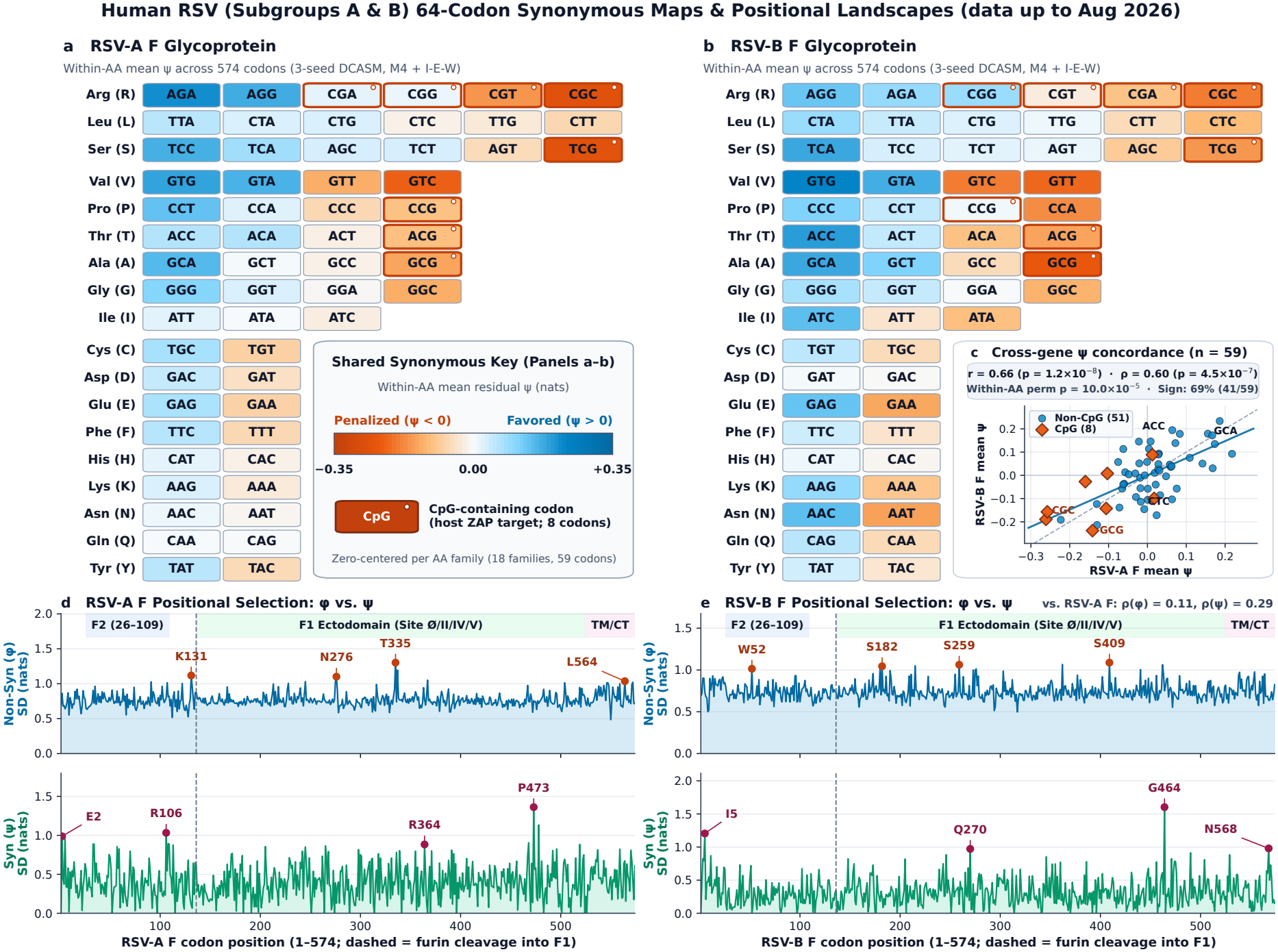
Synonymous selection map for RSV both across codons (top and across sites) bottom).

**Supplementary Figure 9.**
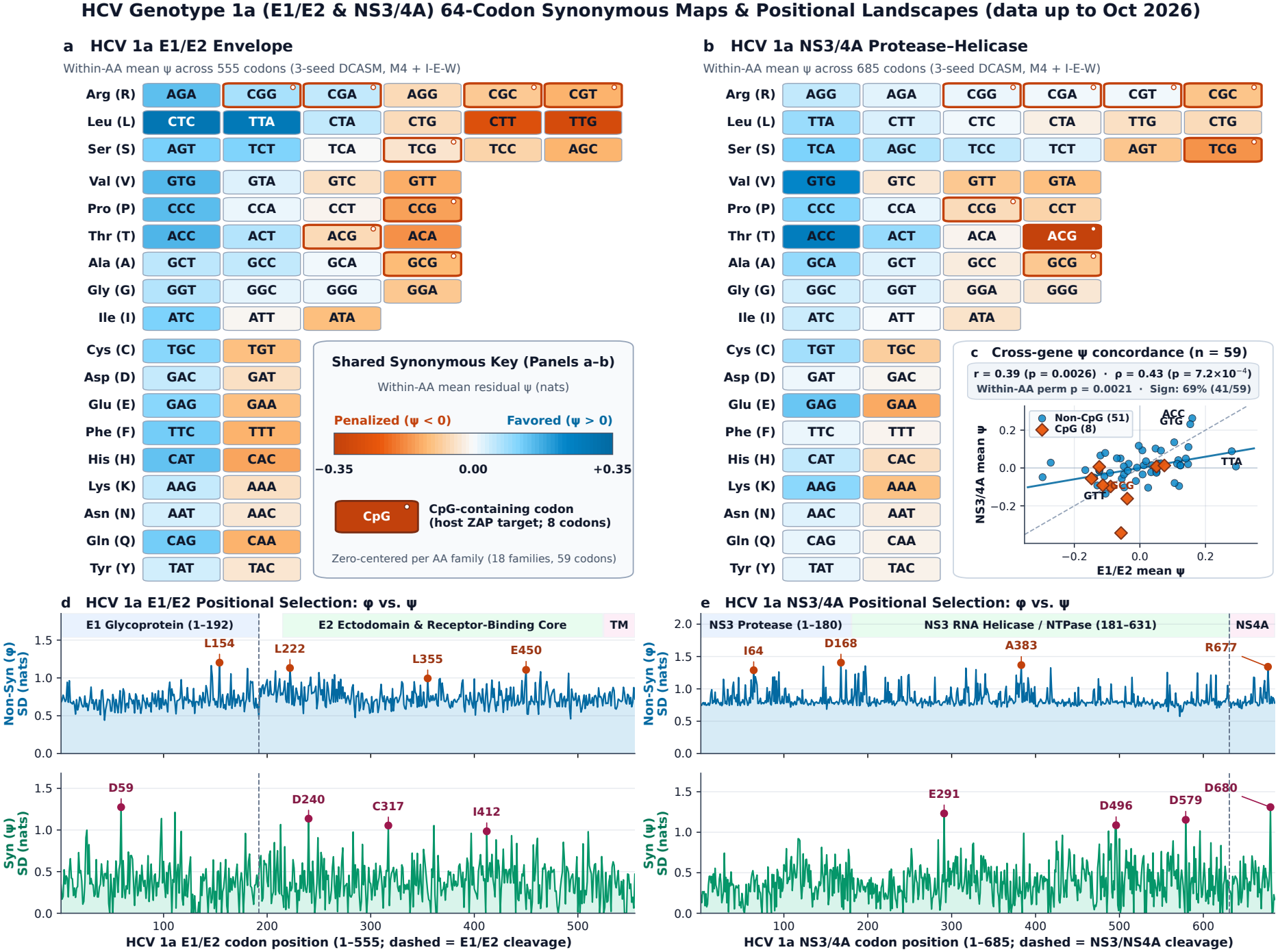
Synonymous selection map for HCV.

**Supplementary Figure 10.**
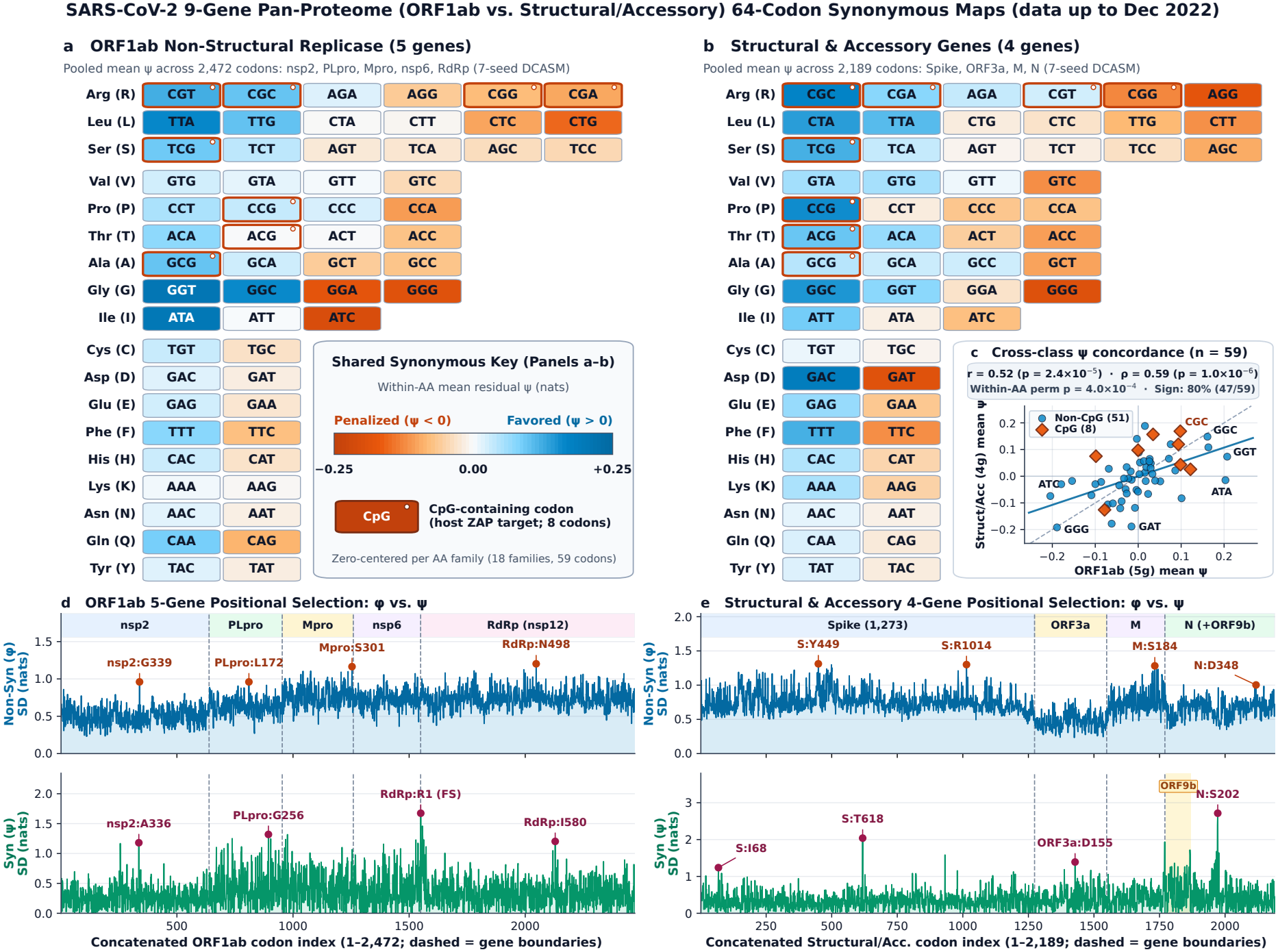
SARS-CoV-2 synonymous selection map for aggregated ORF1ab and structural and accessory genes. Selection against CpG codons is weaker than above examples, and the M4 mutation model for SARS-CoV-2 has a lower CpG rate multiplier (1.38×) than Influenza A H3N2 (2.11×).

**Supplementary Figure 11.**
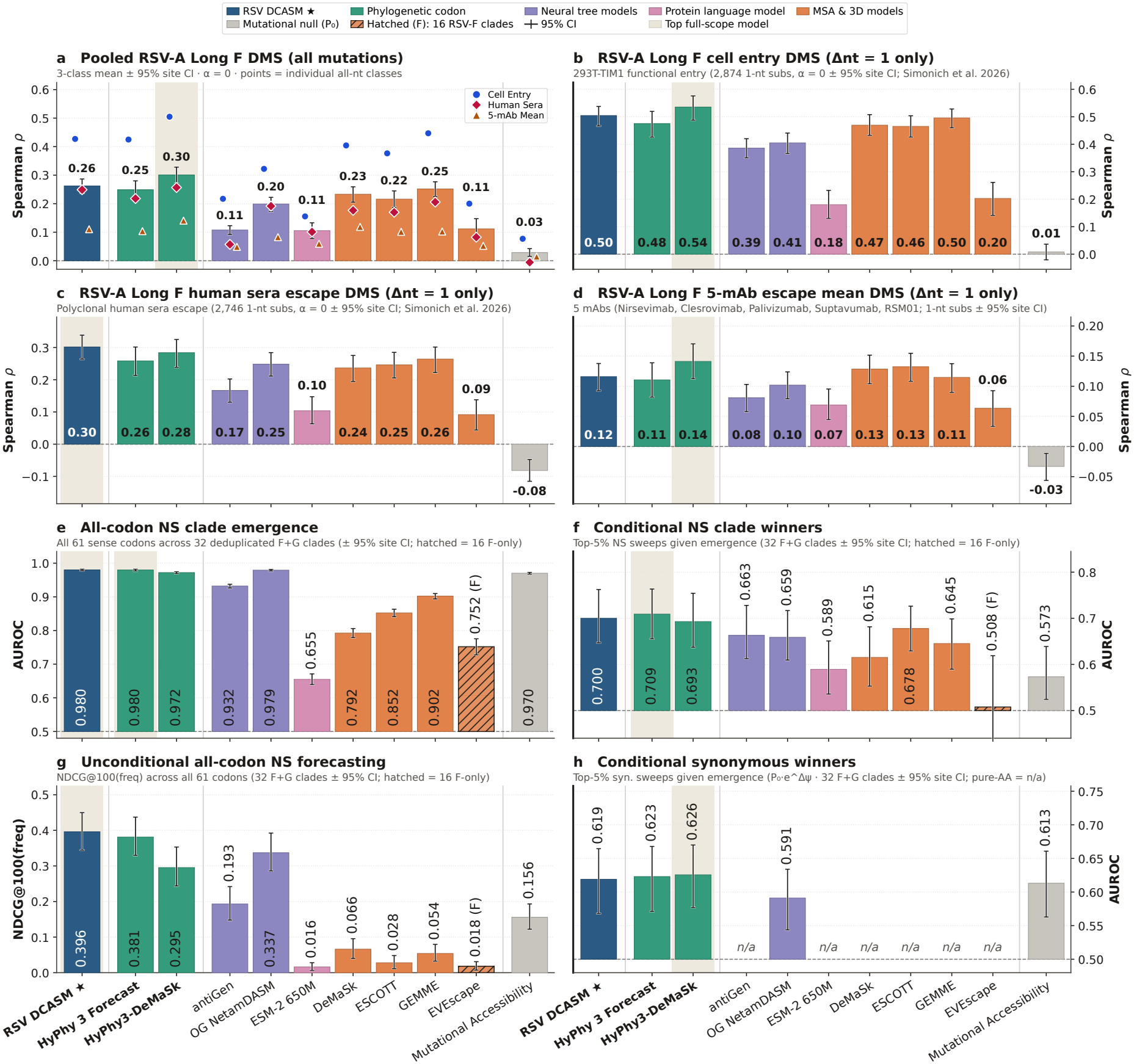
RSV full validation sets across all assays. **a)** RSV-A DMS prediction average across three assay types and across all amino acid changes across codon distances **b)** RSV-A DMS prediction (nt=1 amino acid distances only) using nonsynomous phi (*φ*) parameter for F protein cell entry assay (Simonich et al., 2026). **c)** RSV-A F protein DMS sera escape prediction (nt=1 amino acid distances only; Simonich et al., 2026). **d)** RSV-A F protein antibody escape DMS prediction using spearman rank (nt=1 amino acid distances only) **e)** AUROC on NS clade emergence averages across F and G genes except for EVEscape which has no structure for the G protein. **f)** nonsynonymous conditional winner forecasting AUROC top 5% vs bottom 95% frequency binary prediction **g** unconditional forecasting for nonsynonymous variation in RSV-A and B pooled for F and G clades using NDCG@100(freq) as AUROC gets saturated. **h)** synonymous conditional winner forecasting AUROC top 5% vs bottom 95% frequency binary prediction.

**Supplementary Figure 12.**
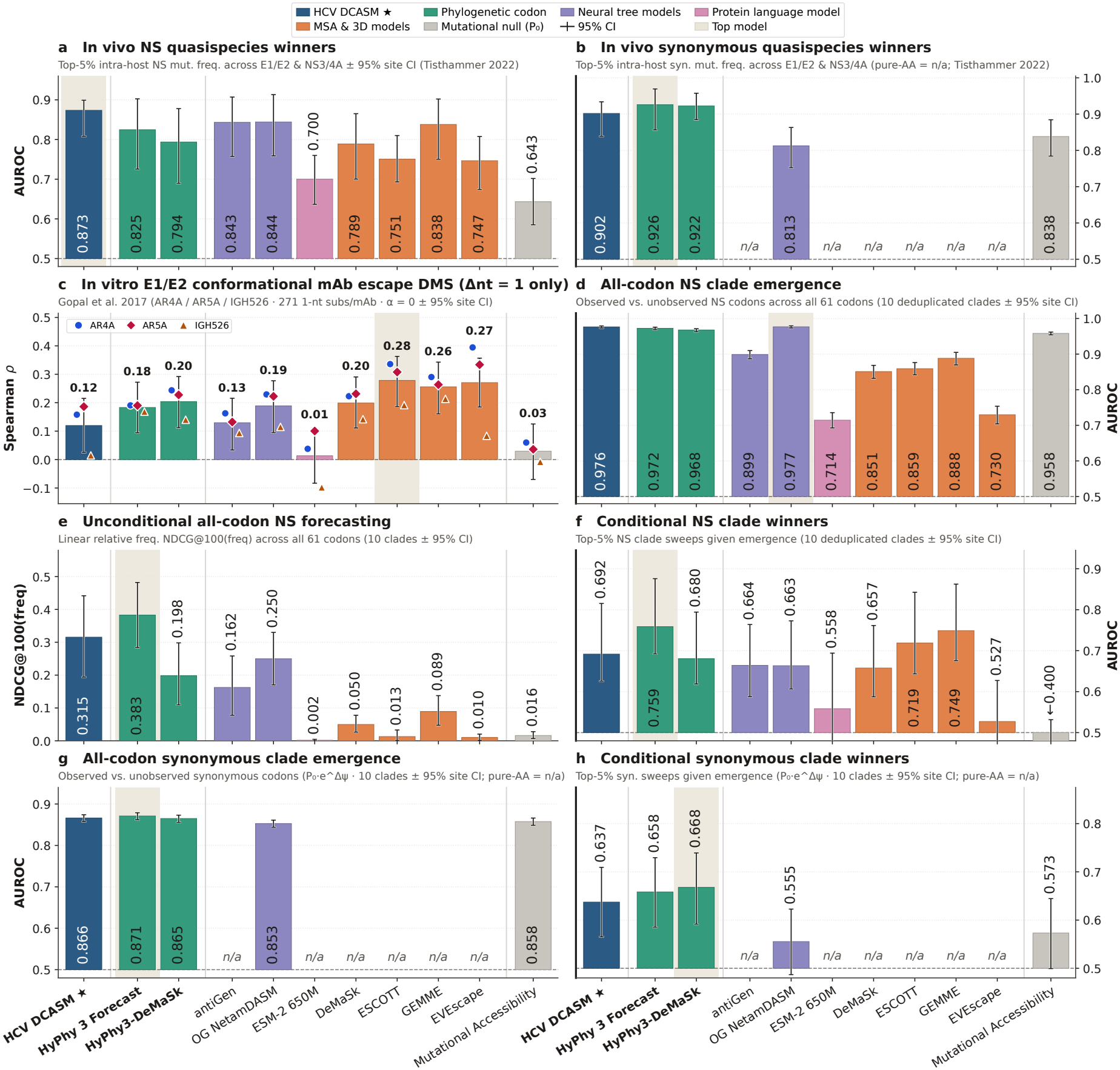
HCV full validation set across eight different metrics. **a-b)** show in vivo chronic patient prediction for **a** nonsynonymous and **b** synonymous variation, binary AUROC prediction for the highest 5% frequency alleles in the population (Tisthammer et al. 2022). **c)** DMS prediction for E1/E2 genes, for three different monoclonal antibodies (jittered points) all data is nt=1 only (Gopal et al. 2017). **d)** Nonsynonymous variation prediction, binary AUROC of if variants are or are not seen in the population from 10 lineages across E1/E2 and NS3/4A. **e)** shows unconditional forecasting of top 5% most common amino acid replacements in each lineage from all possible amino acid replacements at the root sequence of each clade. **f)** AUROC of conditional forecasting of top 5% most common out of the variation observed in each clade. **g)** AUROC of prediction of synonymous emergence, models do similarly to raw mutation probabilities alone. **h)** AUROC of conditional forecasting of most common synonymous mutations within each lineage.

**Supplementary Figure 13.**
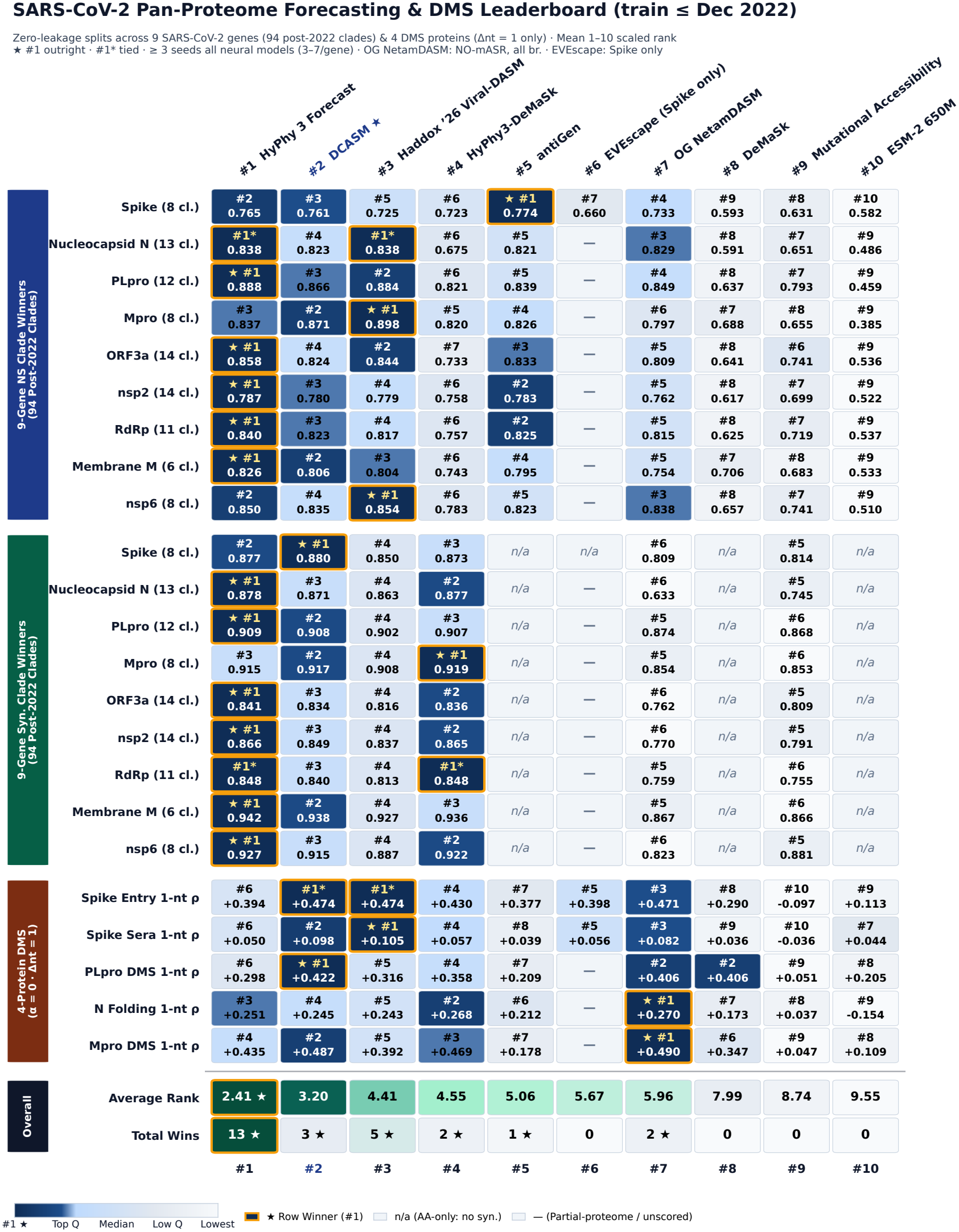
Comparison of 10 models across 23 evolutionary forecasting and Δnt = 1 experimental DMS prediction tasks on SARS-CoV-2 genes. Outright top-performing models (⋆ #1) and ties (#1*) are highlighted for each task and summed in the bottom Total Wins row. Because tasks differ in the number of eligible models, combined rank scores are re-normalised onto a 1–10 scale with 1 + 9(*r* − 1)/(*M_t_* − 1) for each rank *r* and number of eligible models *M_t_* on that task, so the lowest-ranked model always scores an effective 10. Clade AUROCs report per-seed means across independent training seeds (0.821 for DCASM, vs. 0.824 for the 7-seed probability-averaged ensemble in Figure 6a and Supplementary Table 4).

**Supplementary Figure 14.**
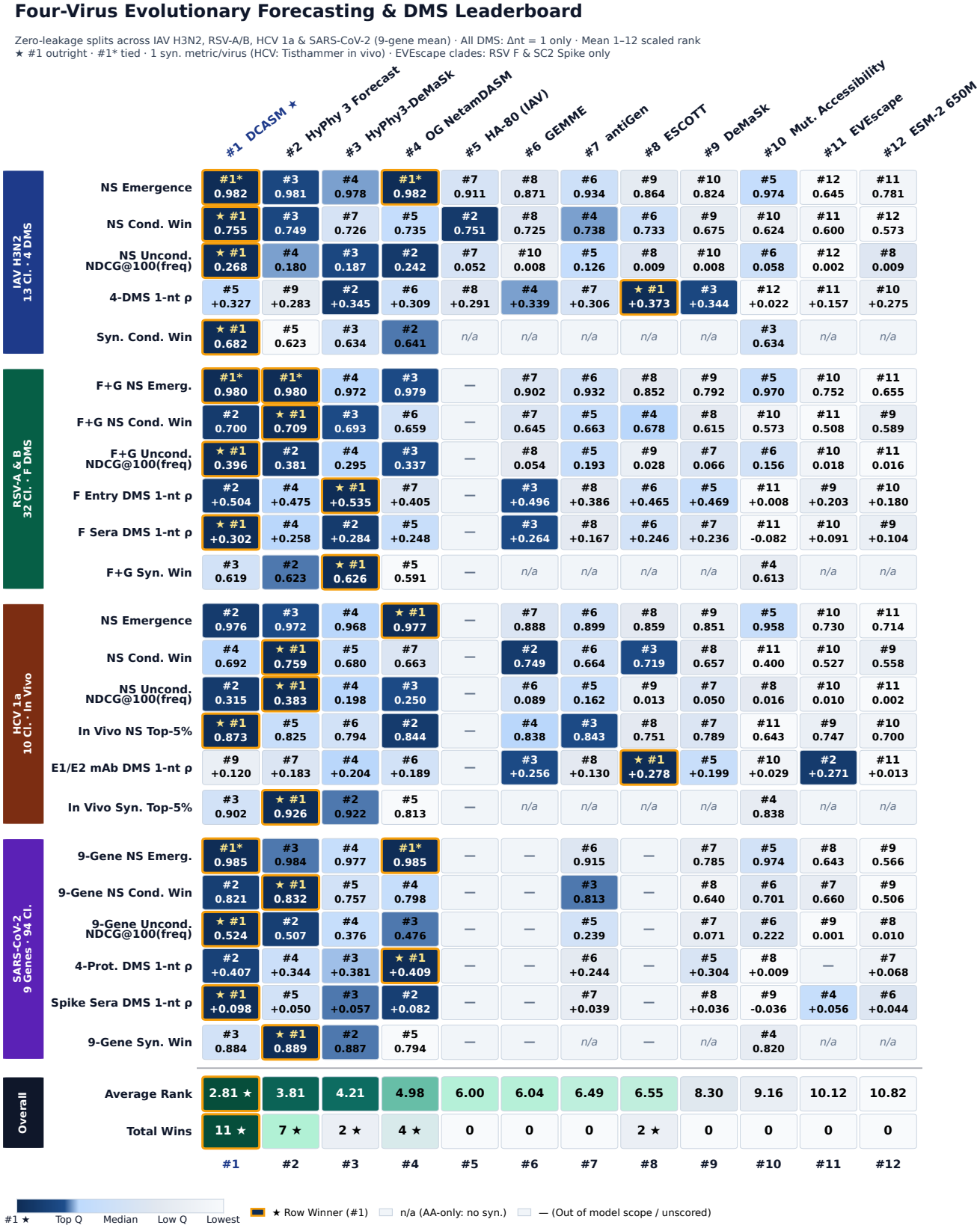
Heatmap of cross assay performance. Heatmap of cross-assay performance across 12 native evolutionary and deep learning models (columns), assessed across 23 inference tasks (rows) across evolutionary forecasting and DMS (nt=1 only) correlations spanning four human RNA viruses: Influenza A H3N2 (5 tasks: 13 post-2014 clades and 4-trait global DMS), RSV-A/B (6 tasks: 32 F+G clades, F cell-entry DMS, and F sera-escape DMS), HCV Genotype 1a (6 tasks: 10 E1/E2 and NS3/4A clades, E1/E2 mAb DMS, and *in vivo* patient quasispecies top-5% nonsynonymous and synonymous winners), and SARS-CoV-2 (6 tasks: 9-gene macro-means across 94 post-2022 clades, 4-protein global DMS, and Spike sera-escape DMS). All viral-trained models were evaluated under identical zero-leakage temporal or clade-disjoint splits, with one synonymous metric included per virus (*in vivo* quasispecies for HCV) and EVEscape clade evaluations restricted to RSV F and SARS-CoV-2 Spike where structures are available (n/a denotes amino acid-only models without synonymous predictions; — denotes tasks outside model scope or unscored). Outright top-performing models (⋆ #1) and ties (#1*) are highlighted for each task and summed in the bottom Total Wins row. Because tasks differ in the number of eligible models, combined rank scores are re-normalised onto a 1–12 scale with 1 + 11(*r* − 1)/(*M_t_* − 1) for each rank *r* and number of eligible models *M_t_* on that task, so the lowest-ranked model always scores an effective 12.

**Supplementary Figure 15.**
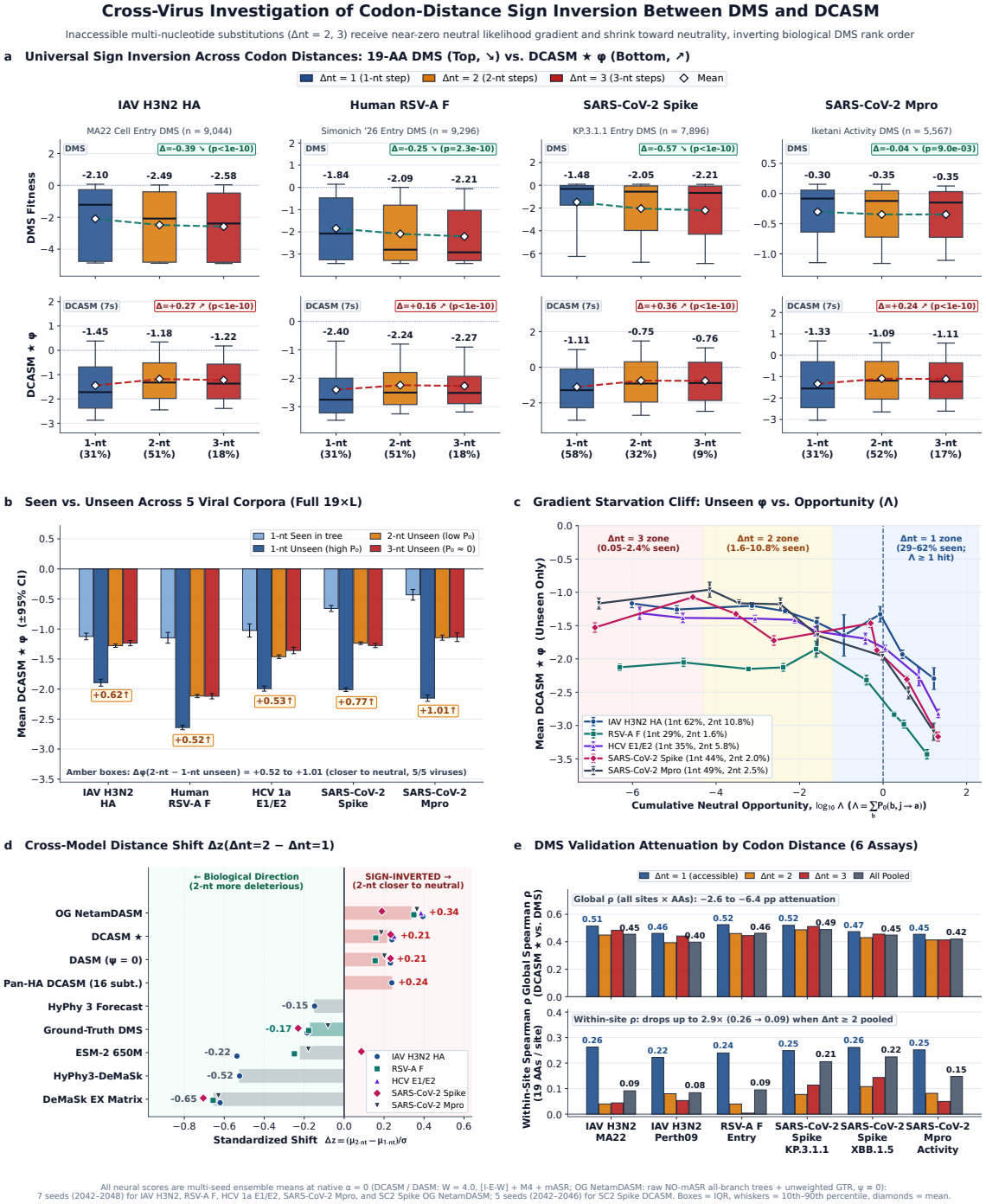
Exploring impact of unseen mutations across different distances. **A)** DMS fitness of mutations across different codon distances relative to the reference strain of the DMS assay (top row) above the DCASM model’s estimated fitness of the mutations, which gets higher at greater Δnt distances in contrast to the DMS which gets lower with distance reflecting the nature of the training regime of DCASM, where the likelihood function is a product of mutational presence and probability. **B)** DCASM’s fitness across all five viral training datasets with mutations categorised by their seen/unseen nature in the phylogeny and codon nucleotide distance. **C)** Estimated fitness impact (y) of unseen mutations by DCASM against their mutation accessibility (x) across the different viral species. Mutations with more mutational opportunity which remain unseen in the phylogeny show lower fitness estimates. **D)** Comparison of the standardized difference between 2-nt and 1-nt fitness scores from the models. The sign inversion of Δnt1> Δnt2 occurs across all codon-phylogenetic neural models (NetamDASM, DCASM, DASM, and Pan-HA DCASM), confirming it arises from sparse mutational opportunity rather than the synonymous head. Models that share biochemical or empirical amino acid exchangeability priors (HyPhy 3 Forecast, HyPhy3-DeMaSk, DeMaSk) or deep alignment information do not show this trend. However the DeMaSk matrix over-estimates the size of the effect relative to the average of DMS assays for each virus shown here. **E)** Spearman correlation between DCASM (*φ* nonsynonymous fitness estimate) and experimental DMS across six assays, 1) across sites (top row) and 2) within sites (bottom row) predictive accuracy is low within sites for amino acid replacements requiring>1 Δnt change.

**Supplementary Figure 16.**
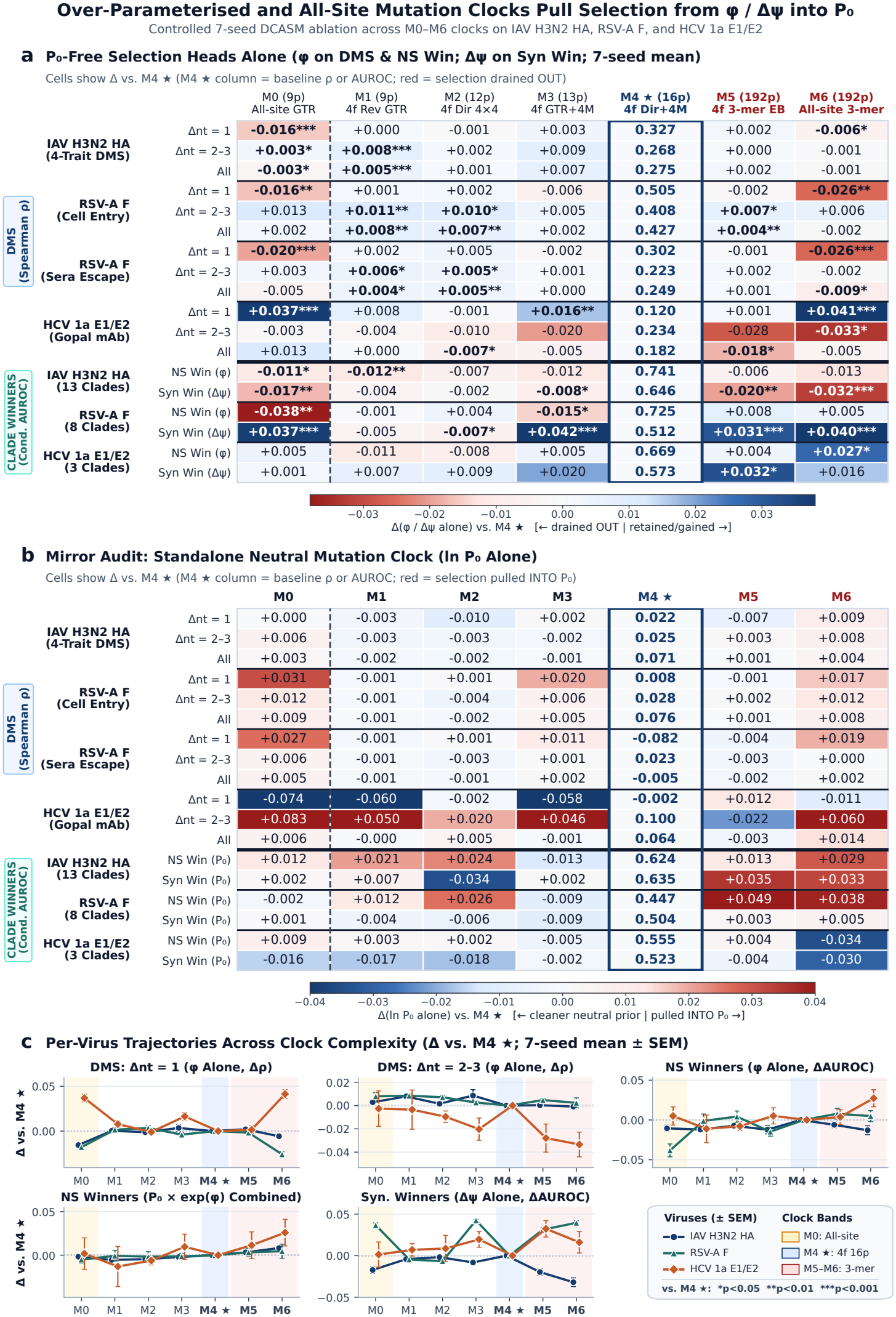
Investigating more complex mutation models’ impacts on model performance. Controlled 7-seed DCASM ablation across mutation-clock complexity (M0–M6: fourfold M1–M5 vs. all-site M0 [9p GTR] and M6 [192p 3-mer]) on IAV H3N2 HA, RSV-A F, and HCV 1a E1/E2. **a**, Strictly mutation-free selection head (*φ*) fitness correlation with DMS (Spearman *ρ*, stratified by Δnt) and nonsynonymous and synonymous Clade Winners; (Δ*ψ* on Synonymous Clade Winners); cells report 7-seed means and Δ vs. M4 (paired *t*-test: *p<0.05 **p<0.01, ***p<0.001; red = selection drained from *φ*/Δ*ψ*). **b**, Mirror evaluation of standalone ln P_0_ on the same tasks (red = selection pulled into P_0_). **c**, Per-virus trajectories (Δ vs. M4, mean ± SEM) across selection heads and combined P_0_ × e*^φ^* NS Clade Winners.

**Supplementary Figure 17.**
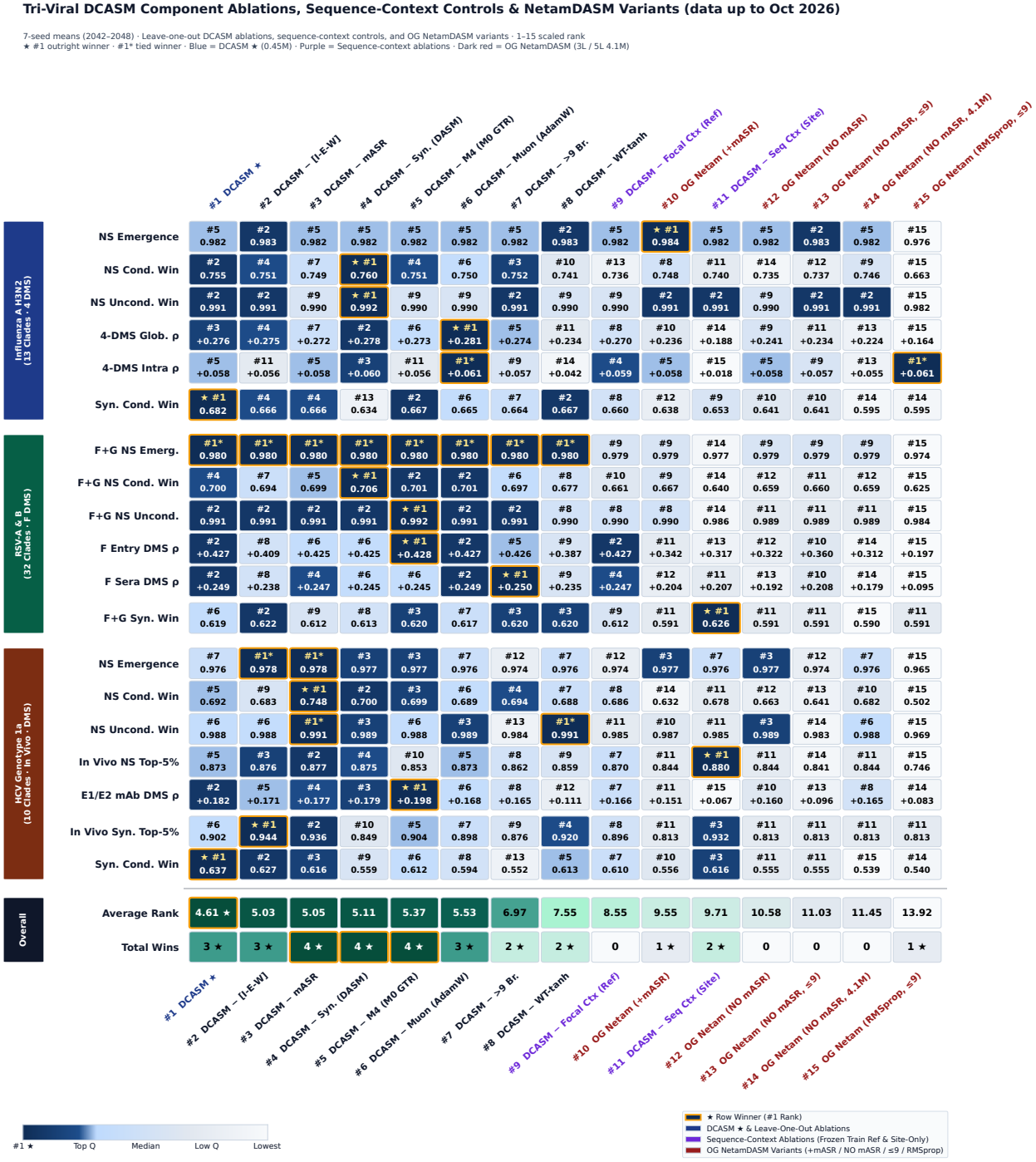
Ablation study of each addition to DCASM vs the original netam DASM antibody model of Matsen et al. (2026). The top performing model of the set is our DCASM implementation however there is some variance around this by task type highlighting the importance of certain features in different contexts. **1)** full DCASM **2)** DCASM with global branch weighting and not the internal-external-weighting by downstream nodes **3)** DCASM without marginal ancestral reconstruction at ancestral nodes-all parsimony UShER branches retained **4)** full DCASM minus the synonymous head **5)** DCASM with a simple GTR model M0 **6)** DCASM with AdamW optimiser **7)** DCASM without mASR and ignoring branches longer than 9nt 8) DCASM with the original wiggle function for fitness of netam DASM from Matsen et al. (2026) **9) f**ull DCASM evaluated using a single frozen training-set consensus sequence embedding instead of the focal lineage root or DMS assay sequence (retaining focal WT re-anchoring and the focal M4 neutral clock) **10)** netam DASM from Matsen et al. (2026) plus mASR and AdamW optimiser **11)** DCASM without sequence-conditioned transformer embeddings, replacing the non-synonymous and synonymous heads with context-free per-site parameter tables receiving no parent-sequence input **12)** netam DASM with adamW **13)** netam DASM with adamW with a 9 mutation cap on branches for PCPs **14)** netam DASM with AdamW using the larger 5-layer (4.1M-parameter) architecture from Matsen et al. (2026) **15)** netam DASM with RMSprop optimiser and a 9 mutation cap on branches for PCPs.

## Supplementary Data Tables

**Supplementary Table 1.**
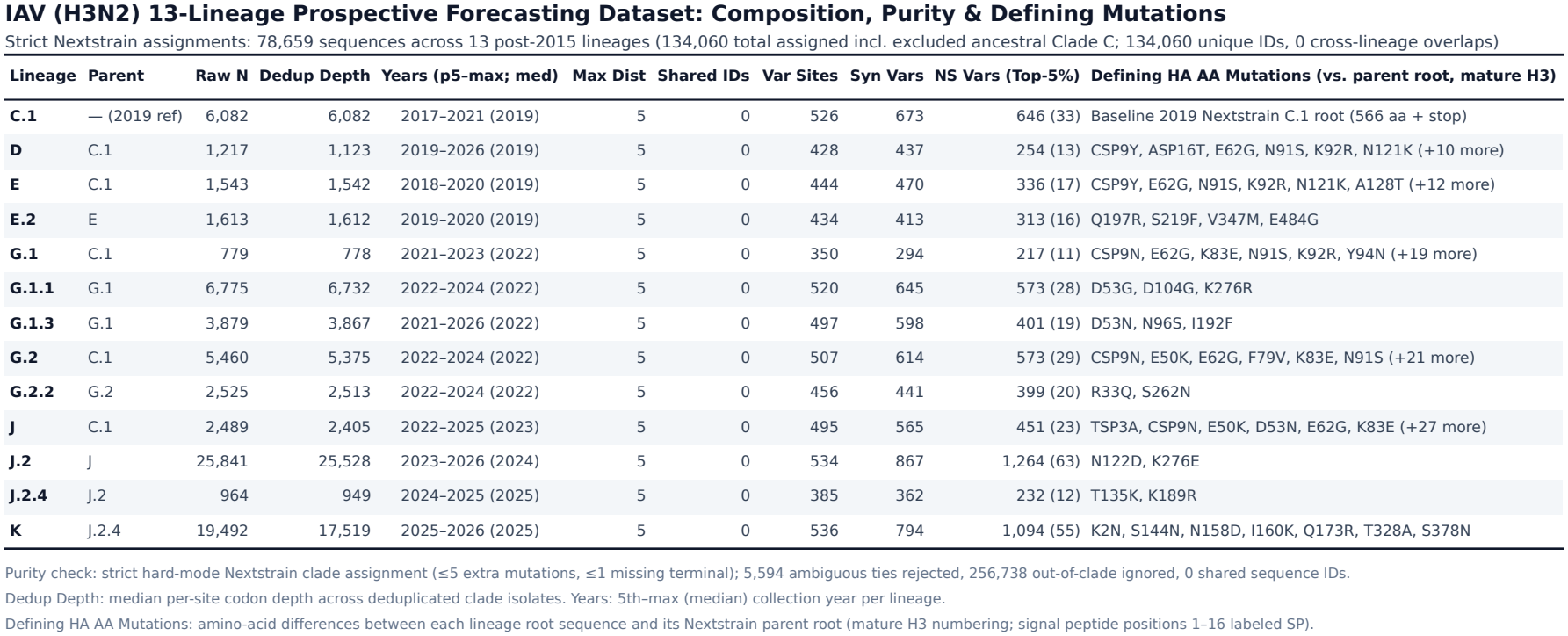
H3N2 HA post 2015 held out data lineage summary.

**Supplementary Table 2.** RSV held out data clade summary.

| **Clade** | **Target** | **Tips (Uniq)** | **Branches** | **Total Muts** | **Syn Muts** | **NS Muts** | **Shared w/ Train** | **NS Unc. NDCG@100(freq)** | **NS Cond. AUROC** | **Clade-Enriched AA Substitutions (≥50% vs. train consensus)** |
|---|---|---|---|---|---|---|---|---|---|---|
| **RSVA_P1_2024** | RSV-A F | 171 (101) | 123 | 232 | 178 | 54 | 0 | 0.421 | 0.726 | T12I (98%) |
| **RSVA_P2_2024** | RSV-A F | 230 (100) | 98 | 152 | 117 | 35 | 0 | 0.325 | 0.832 | V127I (98%) |
| **RSVA_P3_2025** | RSV-A F | 321 (101) | 95 | 140 | 115 | 25 | 0 | 0.295 | 0.838 | T12I (100%), K123R (100%), A23T (97%) |
| **RSVA_P4_2025** | RSV-A F | 187 (106) | 103 | 166 | 127 | 39 | 0 | 0.492 | 0.898 | T12I (100%) |
| **RSVA_P5_2025** | RSV-A F | 240 (111) | 112 | 190 | 161 | 29 | 0 | 0.078 | 0.191 | A518V (92%) |
| **RSVA_P6_2025** | RSV-A F | 225 (119) | 116 | 178 | 153 | 25 | 0 | 0.232 | 0.007 | A103T (99%), T122A (97%) |
| **RSVA_P7_2024** | RSV-A F | 218 (119) | 103 | 166 | 119 | 47 | 0 | 0.364 | 0.942 | S377N (83%) |
| **RSVA_P8_2024** | RSV-A F | 236 (109) | 93 | 149 | 112 | 37 | 0 | 0.254 | 0.612 | A103T (99%), T122A (98%) |
| **RSVB_P1_2020** | RSV-B F | 205 (109) | 106 | 177 | 135 | 42 | 0 | 0.499 | 0.919 | — (matches training consensus) |
| **RSVB_P2_2019** | RSV-B F | 197 (127) | 131 | 368 | 295 | 73 | 0 | 0.281 | 0.598 | — (matches training consensus) |
| **RSVB_P3_2024** | RSV-B F | 313 (128) | 108 | 153 | 116 | 37 | 0 | 0.386 | 0.659 | S211N (100%), S190N (100%), S389P (98%) |
| **RSVB_P4_2026** | RSV-B F | 356 (147) | 149 | 239 | 186 | 53 | 0 | 0.518 | 0.919 | S389P (100%), S211N (100%), S190N (100%), R42K (97%) |
| **RSVB_P5_2024** | RSV-B F | 206 (133) | 118 | 176 | 134 | 42 | 0 | 0.540 | 0.970 | S211N (100%), S190N (100%), S389P (88%) |
| **RSVB_P6_2023** | RSV-B F | 252 (143) | 130 | 193 | 147 | 46 | 0 | 0.318 | 0.592 | S211N (100%), S190N (100%), S389P (98%), R42K (96%) |
| **RSVB_P7_2025** | RSV-B F | 372 (153) | 157 | 269 | 213 | 56 | 0 | 0.493 | 0.836 | S190N (100%), S389P (99%), S211N (99%), R42K (94%) |
| **RSVB_P8_2024** | RSV-B F | 409 (173) | 157 | 230 | 158 | 72 | 0 | 0.345 | 0.831 | S211N (100%), S190N (100%), S389P (96%) |
| **RSVA_P1_2024** | RSV-A G | 177 (107) | 129 | 285 | 121 | 164 | 0 | 0.769 | 0.832 | T113I (100%), V131D (99%), H266L (99%), H258Q (99%) (+4 more) |
| **RSVA_P2_2024** | RSV-A G | 242 (110) | 107 | 171 | 86 | 85 | 0 | 0.386 | 0.688 | L142S (100%), T296A (99%), E224V (98%), T295I (97%) |
| **RSVA_P3_2025** | RSV-A G | 335 (112) | 100 | 179 | 82 | 97 | 0 | 0.450 | 0.884 | T113I (100%), N178G (100%), A57T (100%), V131D (99%) (+3 more) |
| **RSVA_P4_2025** | RSV-A G | 190 (109) | 111 | 214 | 94 | 120 | 0 | 0.602 | 0.907 | T295K (100%), H67N (100%), H258Q (100%), K221R (99%) (+7 more) |
| **RSVA_P5_2025** | RSV-A G | 286 (111) | 115 | 170 | 72 | 98 | 0 | 0.229 | 0.635 | V225A (100%), T296A (100%), L142S (100%), L290P (98%) (+1 more) |
| **RSVA_P6_2025** | RSV-A G | 244 (110) | 102 | 154 | 63 | 91 | 0 | 0.394 | 0.465 | P206Q (100%), L286P (100%), L248I (100%), K209R (100%) (+4 more) |
| **RSVA_P7_2024** | RSV-A G | 223 (110) | 104 | 169 | 73 | 96 | 0 | 0.304 | 0.654 | V225A (100%), T296A (99%), L142S (99%), L247P (98%) (+5 more) |
| **RSVA_P8_2024** | RSV-A G | 227 (122) | 112 | 176 | 65 | 111 | 0 | 0.272 | 0.549 | T295I (100%), P206Q (100%), L248I (100%), K209R (100%) (+4 more) |
| **RSVB_P1_2020** | RSV-B G | 174 (102) | 115 | 233 | 102 | 131 | 0 | 0.638 | 0.858 | T137I (97%), A131T (91%), P230L (53%), H266Y (50%) |
| **RSVB_P2_2019** | RSV-B G | 152 (109) | 117 | 291 | 121 | 170 | 0 | 0.694 | 0.831 | T137I (97%), A131T (97%), H266Y (83%), T250I (63%) |
| **RSVB_P3_2024** | RSV-B G | 194 (113) | 121 | 248 | 132 | 116 | 0 | 0.363 | 0.696 | S256P (100%), P222L (99%), P215S (99%), S100G (98%) |
| **RSVB_P4_2026** | RSV-B G | 242 (108) | 108 | 200 | 104 | 96 | 0 | 0.278 | 0.605 | S256P (100%), S100G (100%), P215S (100%), F168Y (100%) (+1 more) |
| **RSVB_P5_2024** | RSV-B G | 183 (131) | 124 | 234 | 124 | 110 | 0 | 0.250 | 0.393 | S100G (99%), S256P (98%), P222L (98%), P215S (95%) |
| **RSVB_P6_2023** | RSV-B G | 256 (156) | 163 | 296 | 147 | 149 | 0 | 0.256 | 0.574 | S256P (100%), P222L (99%), P215S (99%), T139I (97%) (+1 more) |
| **RSVB_P7_2025** | RSV-B G | 303 (187) | 193 | 436 | 207 | 229 | 0 | 0.561 | 0.757 | P215S (100%), S100G (98%), S256P (97%), P222L (93%) |
| **RSVB_P8_2024** | RSV-B G | 373 (176) | 186 | 336 | 184 | 152 | 0 | 0.385 | 0.703 | P215S (100%), S100G (99%), P222L (98%), S256P (97%) |

Zero-leakage check: all 16 held-out clades were pruned from the UShER tree BEFORE two-pass GTR+F+G4 mASR, GTR fitting, & exact-CDS purge; 0 shared nodes, 0 descendant leaks, 0 shared CDSs.
DCASM Scores: per-clade RSV DCASM ★ Unconditional NS NDCG@100(freq) (mean 0.396; median 0.374) & Conditional Winner AUROC (mean 0.700; median 0.715).
Clade-Enriched AA Substitutions: AA states present in ≥50% of held-out branches in that clade differing from training consensus across scorable sense sites (excluding unmapped RSV-A/B G sites).

**Supplementary Table 3.** HCV held out data clade summary.

| **Clade** | **Target** | **Tips (Uniq)** | **Branches** | **Total Muts** | **Syn Muts** | **NS Muts** | **Shared w/ Train** | **NS Unc. NDCG@100(freq)** | **NS Cond. AUROC** | **Clade-Enriched AA Substitutions (≥50% vs. train consensus)** |
|---|---|---|---|---|---|---|---|---|---|---|
| **E1E2_P1_2008** | E1/E2 | 101 (101) | 131 | 254 | 200 | 54 | 0 | 0.170 | 0.585 | Y283H (100%), Y253R (100%), V442L (100%), V379A (100%), V196A (100%) (+25 more) |
| **E1E2_P2_2005** | E1/E2 | 160 (109) | 207 | 332 | 126 | 206 | 0 | 0.485 | 0.918 | Y283H (100%), V51M (100%), V379A (100%), V372A (100%), V196L (100%) (+35 more) |
| **E1E2_P3_2002** | E1/E2 | 259 (139) | 300 | 497 | 318 | 179 | 0 | 0.301 | 0.664 | V379A (100%), T197S (100%), T139A (100%), S282R (100%), P270R (100%) (+18 more) |
| **NS34A_P1** | NS3/4A | 100 (100) | 122 | 276 | 255 | 21 | 0 | 0.126 | 0.128 | V674A (100%), V382T (100%), V358A (100%), T98S (100%), T185S (100%) (+6 more) |
| **NS34A_P2** | NS3/4A | 114 (114) | 154 | 356 | 312 | 44 | 0 | 0.274 | 0.853 | V615I (100%), V29A (100%), L557F (100%), K469R (100%), I660V (100%) (+2 more) |
| **NS34A_P3** | NS3/4A | 113 (111) | 174 | 540 | 456 | 84 | 0 | 0.109 | 0.838 | Q80K (100%), L557F (100%), I660V (100%), I586T (100%), I248V (100%) (+2 more) |
| **NS34A_P4** | NS3/4A | 111 (111) | 176 | 905 | 813 | 92 | 0 | 0.406 | 0.750 | V318T (100%), T61S (100%), F197Y (100%), I386V (99%), Q195E (62%) (+3 more) |
| **NS34A_P5_2016** | NS3/4A | 101 (101) | 207 | 4,518 | 3,921 | 597 | 0 | 0.692 | 0.872 | I248V (87%), V358A (84%), L557F (72%), N174S (59%) |
| **NS34A_P6_2004** | NS3/4A | 186 (114) | 213 | 318 | 179 | 139 | 0 | 0.057 | 0.577 | V55I (100%), T54S (100%), Q80K (100%), L557F (100%), L384M (100%) (+4 more) |
| **NS34A_P7_2005** | NS3/4A | 115 (115) | 213 | 3,711 | 3,176 | 535 | 0 | 0.534 | 0.731 | A91S (100%), L557F (99%), I248V (99%), V615I (77%) |

Zero-leakage check: all 10 parallel clades (N\_dedup ≥ 100 unique CDSs, ≤8 major sweeps) were isolated pre-mASR with exact-CDS collision purge; 0 shared nodes, 0 descendant leaks, 0 shared CDSs.
DCASM Scores: per-clade HCV DCASM ★ Unconditional NS linear-frequency NDCG@100(freq) & Conditional Top-5% Winner AUROC across the 10 canonical deduplicated clades.
Clade-Enriched AA Substitutions: amino-acid states present in ≥50% of held-out branches in that clade that differ from the training-set consensus.

**Supplementary Table 4.**
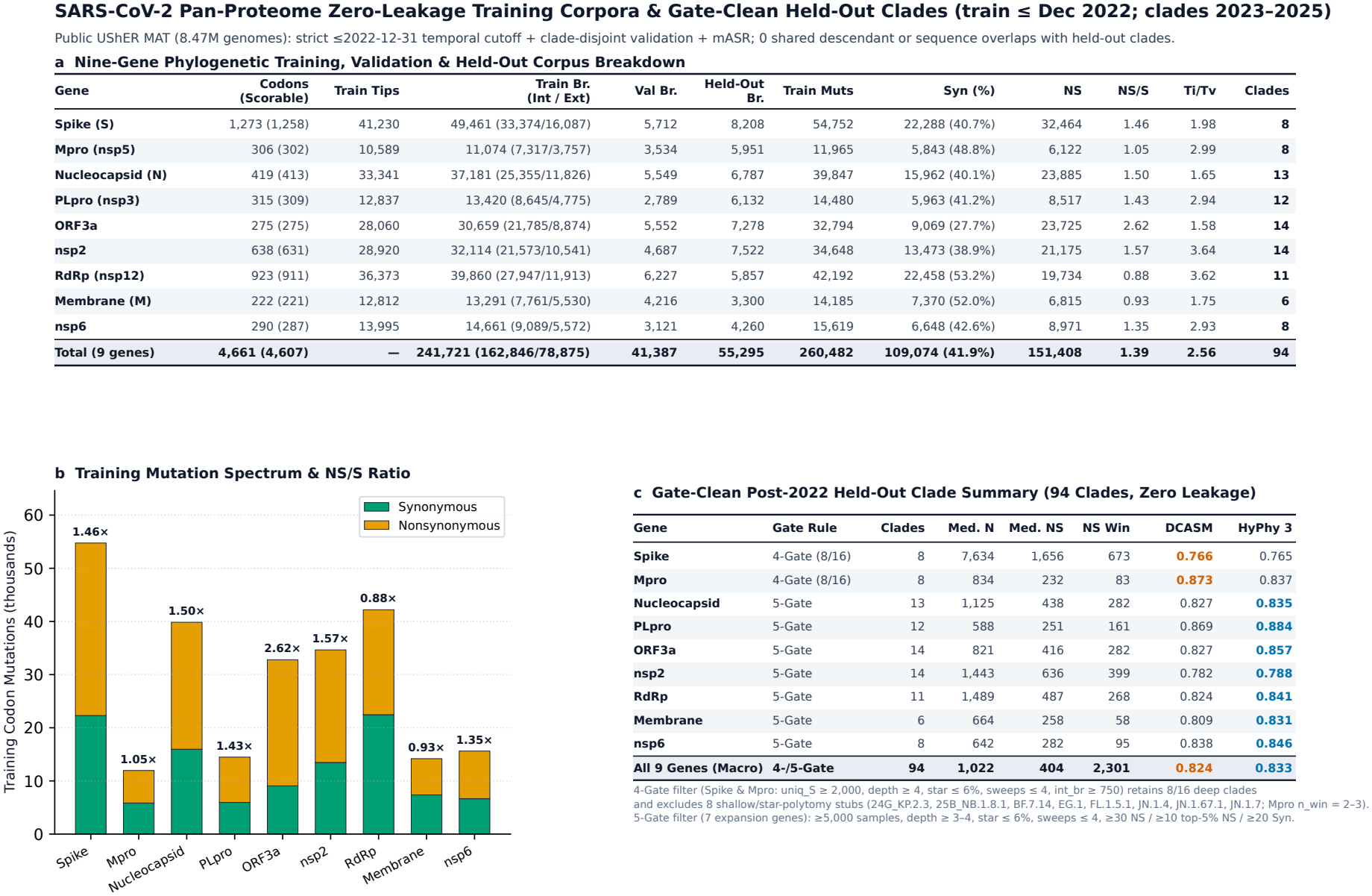
SARS-CoV-2 held out data summary.

| **Gene** | **Codons<br>(Scorable)** | **Train Tips** | **Train Br.<br>(Int / Ext)** | **Val Br.** | **Held-Out Br.** | **Train Muts** | **Syn (%)** | **NS** | **NS/S** | **Ti/Tv** | **Clades** |
|---|---|---|---|---|---|---|---|---|---|---|---|
| **Spike (S)** | 1,273 (1,258) | 41,230 | 49,461 (33,374/16,087) | 5,712 | 8,208 | 54,752 | 22,288 (40.7%) | 32,464 | 1.46 | 1.98 | **8** |
| **Mpro (nsp5)** | 306 (302) | 10,589 | 11,074 (7,317/3,757) | 3,534 | 5,951 | 11,965 | 5,843 (48.8%) | 6,122 | 1.05 | 2.99 | **8** |
| **Nucleocapsid (N)** | 419 (413) | 33,341 | 37,181 (25,355/11,826) | 5,549 | 6,787 | 39,847 | 15,962 (40.1%) | 23,885 | 1.50 | 1.65 | **13** |
| **PLpro (nsp3)** | 315 (309) | 12,837 | 13,420 (8,645/4,775) | 2,789 | 6,132 | 14,480 | 5,963 (41.2%) | 8,517 | 1.43 | 2.94 | **12** |
| **ORF3a** | 275 (275) | 28,060 | 30,659 (21,785/8,874) | 5,552 | 7,278 | 32,794 | 9,069 (27.7%) | 23,725 | 2.62 | 1.58 | **14** |
| **nsp2** | 638 (631) | 28,920 | 32,114 (21,573/10,541) | 4,687 | 7,522 | 34,648 | 13,473 (38.9%) | 21,175 | 1.57 | 3.64 | **14** |
| **RdRp (nsp12)** | 923 (911) | 36,373 | 39,860 (27,947/11,913) | 6,227 | 5,857 | 42,192 | 22,458 (53.2%) | 19,734 | 0.88 | 3.62 | **11** |
| **Membrane (M)** | 222 (221) | 12,812 | 13,291 (7,761/5,530) | 4,216 | 3,300 | 14,185 | 7,370 (52.0%) | 6,815 | 0.93 | 1.75 | **6** |
| **nsp6** | 290 (287) | 13,995 | 14,661 (9,089/5,572) | 3,121 | 4,260 | 15,619 | 6,648 (42.6%) | 8,971 | 1.35 | 2.93 | **8** |
| **Total (9 genes)** | **4,661 (4,607)** | **—** | **241,721 (162,846/78,875)** | **41,387** | **55,295** | **260,482** | **109,074 (41.9%)** | **151,408** | **1.39** | **2.56** | **94** |
| **Gene** | **Gate Rule** | **Clades** | **Med. N** | **Med. NS** | **NS Win** | **DCASM** | **HyPhy 3** |  |  |  |  |
| **Spike** | 4-Gate (8/16) | 8 | 7,634 | 1,656 | 673 | **0.766** | 0.765 |  |  |  |  |
| **Mpro** | 4-Gate (8/16) | 8 | 834 | 232 | 83 | **0.873** | 0.837 |  |  |  |  |
| **Nucleocapsid** | 5-Gate | 13 | 1,125 | 438 | 282 | 0.827 | **0.835** |  |  |  |  |
| **PLpro** | 5-Gate | 12 | 588 | 251 | 161 | 0.869 | **0.884** |  |  |  |  |
| **ORF3a** | 5-Gate | 14 | 821 | 416 | 282 | 0.827 | **0.857** |  |  |  |  |
| **nsp2** | 5-Gate | 14 | 1,443 | 636 | 399 | 0.782 | **0.788** |  |  |  |  |
| **RdRp** | 5-Gate | 11 | 1,489 | 487 | 268 | 0.824 | **0.841** |  |  |  |  |
| **Membrane** | 5-Gate | 6 | 664 | 258 | 58 | 0.809 | **0.831** |  |  |  |  |
| **nsp6** | 5-Gate | 8 | 642 | 282 | 95 | 0.838 | **0.846** |  |  |  |  |
| **All 9 Genes (Macro)** | **4-/5-Gate** | **94** | **1,022** | **404** | **2,301** | **0.824** | **0.833** |  |  |  |  |

4-Gate filter (Spike & Mpro: uniq\_S ≥ 2,000, depth ≥ 4, star ≤ 6%, sweeps ≤ 4, int\_br ≥ 750) retains 8/16 deep clades and excludes 8 shallow/star-polytomy stubs (24G\_KP.2.3, 25B\_NB.1.8.1, BF.7.14, EG.1, FL.1.5.1, JN.1.4, JN.1.67.1, JN.1.7; Mpro n\_win = 2–3).
5-Gate filter (7 expansion genes): ≥5,000 samples, depth ≥ 3–4, star ≤ 6%, sweeps ≤ 4, ≥30 NS / ≥10 top-5% NS / ≥20 Syn.

## GISAID Acknowledgements

Supplementary Appendix All genome sequences and associated metadata supporting the findings of this study can be accessed through the persistent digital object identifier https://doi.org/10.55876/gis8.260501cz and https://doi.org/10.55876/gis8.261208om.

In addition to the minted DOI, GISAID also communicates the aggregation of GISAID accession numbers (EPI_ISL_IDs) through the corresponding EPI_SET_260501cz and EPI_SET_261208om identifiers to facilitate both, the acknowledgment of all data contributors and the direct retrieval of the underlying data from GISAID used in this study.

## Influenza Virus Segments Data Summary

| **GISAID identifier** | **DOI** | **Viruses** | **Collection range** | **Countries** |
|---|---|---|---|---|
| EPI_SET_260501cz | https://doi.org/10.55876/gis8.260501cz | 91,463 | 1905-07-13 to 2026-02-06 | 173 |
| EPI_SET_261208om | https://doi.org/10.55876/gis8.261208om | 12,681,228 | 2019-12-24 to 2026-10-22 | 223 |

